# Structure search inflates the apparent performance of interpretable gene regulatory models on genetic perturbation data

**DOI:** 10.64898/2026.11.28.769847

**Authors:** Anees Ahmed Mahaboob Ali, Radhakrishnan Delhibabu, Everette Jacob Remington Nelson

## Abstract

Deep learning predictors of genetic perturbation response do not reliably outperform linear baselines, and interpretable mechanistic models compiled from a sparse signed regulatory graph have been proposed as an alternative. Evaluations of such models often report the best score obtained by searching candidate structures, judged against random structures of the same size. We compiled structures from seven sources into a single executable grammar and scored them using a leave-one-perturbation-out protocol on a genome-scale CD4+ T cell perturbation atlas. On the twelve modules where a regularised linear map exceeds its own random-structure null, no structure source outperforms it; pooled across 47 held-out folds, the strongest out-of-fold search scores 0.166 below. A search over approximately 13,000 structures, permitted to select on the folds it is scored on, exceeds the linear map in 11 of 12 modules. The identical search on data with the perturbation-to-response pairing destroyed also exceeds the linear map in 11 of 12 modules, at a median of 88% of the real search score. A language-model proposer changes its structure when shown the response data, relative to a permutation control, but does not approach the linear map. The apparent advantage of a searched structure reflects selection over the search space; a random-structure distribution estimates a single draw, whereas the search reports a maximum.

## 1. Introduction

Predicting the transcriptional response to an unmeasured genetic perturbation can now be tested at scale, because pooled CRISPR screens with single-cell transcriptomic readout [1–3] measure the response of thousands of genes to thousands of targeted interventions. Transcriptional interference and activation systems [4] have been scaled to genome-wide libraries in immortalised lines [5], to combinatorial perturbation of interacting gene pairs [6], to patient-derived models [7], and most recently to primary human CD4+ T cells, where a CRISPR interference library targeting 12,748 genes was applied across resting and two stimulated states in four donors [8]. These resources have motivated a substantial modelling effort, with approaches spanning autoencoder-based models [9,10], graph neural networks with knowledge-graph priors [11], transformer-based foundation models [12,13], and network-informed simulators [14].

Systematic comparisons, however, have found that these models offer little gain over simple baselines. Benchmarking five foundation models and two additional deep learning architectures against deliberately simple linear and mean-based baselines, Ahlmann-Eltze and colleagues found that none outperformed the baselines for single- or double-perturbation prediction, and that, for unseen genes, deep models did not beat predicting the training mean [15]. Independent evaluation frameworks have reached compatible conclusions. Systema shows that much of the apparent performance of these models reflects systematic variation shared across perturbations rather than perturbation-specific response [16]; PerturBench finds simpler architectures generally competitive with more complex ones under harmonised evaluation [17]; and the first Arc Virtual Cell Challenge reported that submitted models did not consistently outperform naive baselines across metrics [18]. A recent analysis extends the finding downstream, holding a causal discovery algorithm fixed and varying only the data source: predictions from four current models, including the 2025 Arc Institute STATE model, inflate perturbation effect sizes, and none recovers the network that the algorithm recovers from measured data [19]. The atlas used here reports a related measurement, reconstructing an observational Th1/Th2 polarisation signature from its perturbation effects at R = 0.39 on held-out genes within its discovery cohort and R = 0.27 in an independent replication cohort, which is presented as a successful reconstruction rather than as a limit on prediction [8].

The negative picture is not settled; the remaining disagreement concerns how performance is measured. Across 14 datasets and 18 metrics, Miller and colleagues report that several standard benchmarking metrics, mean squared error and control-referenced delta correlation among them, are poorly calibrated in the sense that they are insensitive to genuine predictive performance, and that under rank-based and differential-expression-weighted metrics deep models do outperform uninformative baselines [20]. The metric used on the primary atlas is of that second kind, a rank-based overlap restricted to each perturbation’s own differentially expressed set, so the comparisons reported below are not resting on a metric that absorbs real performance. The question asked here is also narrower than the question of whether deep models work: it is whether supplying an explicit regulatory structure improves on a linear map under a fixed protocol, and whether the way such structure is usually selected supports the comparison at all.

Two responses to the negative finding are active in the literature. The first holds that unconstrained predictors lack the appropriate inductive bias, and that explicit mechanistic structure should generalise where a black-box regression does not. That proposal has a long lineage: Boolean and logic-based models of regulatory circuits can be synthesised from experimental data by constraint solving [21,22] or fitted to perturbation data by optimisation [23], producing a runnable, inspectable artefact rather than a fitted function. The second response automates the proposal of such structure. Large language models have been used as mechanism generators for ecosystem dynamics [24], for latent dynamical systems in chemical kinetics, physiology and electrophysiology under adaptive experimental design [25], and for regulatory network inference [26]. These proposals are generally assessed by whether the implied edges are biologically plausible, whether they agree with curated annotations, or whether their removal degrades the fit. Direct tests of that assessment strategy have been unfavourable: contrastive evaluation of language-model perturbation reasoning finds convincing mechanistic rationales attached to predictions that underperform a gene-frequency baseline and collapse to chance at per-gene resolution [27], and gene-level benchmarking finds model accuracy tracking how much research attention a gene has received, with hallucination concentrated on sparsely annotated genes [28]. In physical-science discovery, the converse has been reported: predictive accuracy does not guarantee explanatory quality [29].

The evaluation of searched structure carries a further hazard that is well characterised in statistics and largely absent from practice in this area. Reporting the best score found across a large space of candidate structures is a selection procedure, and the resulting estimate is biased upward by an amount that grows with the size of the search. Screening regressors and then reporting the fit of the selected model produces apparently significant results on pure noise [30]; selecting hyperparameters or features using the same data on which performance is then reported yields optimistically biased error estimates [31,32]. The remedy is equally well established: assess the whole procedure against its own behaviour under a null generated by permuting the labels whose relationship to the predictors is the object of inference [33– 35]. The prevailing convention in regulatory structure learning instead compares a searched structure against the mean or an upper percentile of a distribution of independently drawn random structures. These estimate different quantities, and the discrepancy is proportional to the search size. Interventional causal structure learning encounters a parallel difficulty from a different direction. Theory establishes that interventions improve identifiability of causal structure [36,37], and a range of algorithms exploit interventional data for this purpose [38–41]. Benchmarked on synthetic data under favourable conditions, meaning strong interventions, large samples and low measurement noise, these methods recover networks accurately; benchmarked on real single-cell CRISPR data, performance is unreliable, limited by technical and biological noise and by scalability [42]. CausalBench reports the same gap at a larger scale, with theoretically grounded causal models outperformed by simple empirical approaches [43], while benchmarking and reviews of regulatory network inference more broadly report only moderate accuracy and no agreed-upon ground truth against which to measure it [44,45]. Those benchmarks score recovered edges against curated annotation rather than against held-out prediction, and do not apply a permutation control to the search itself.

Here we ask whether an interpretable structural model of gene regulation predicts held-out perturbation responses better than a regularised linear map [46], with structure supplied from any available source. We compile seven structural sources and four non-structural baselines using a single executable grammar, a single fitting objective, and a single evaluation protocol, so that the only quantity varying across the comparison is the origin of the edges. The primary substrate is the CD4+ T cell atlas [8]; a K562 CRISPR activation dataset [6] provides the combinatorial case and a second-atlas comparison. We find that no structure source outperforms the linear baseline. A search allowed to select on the folds it is scored on appears to do so, but the same search applied to data with the signal removed reaches a median of 88% of its score, which locates the apparent advantage in selection rather than in recovered regulatory signal.

## 2. Materials and methods

### 2.1 Data

Two publicly available atlases were analysed. The primary atlas is a genome-scale CRISPR interference Perturb-seq atlas of primary human CD4+ T cells [8], used in its deposited form as differential-expression summary statistics comprising log fold change, adjusted p-value and z-score for each of 33,983 perturbation-by-condition pairs against 10,282 measured genes across resting, 8 h stimulated, and 48 h stimulated states; analyses use the 8 h state unless otherwise stated. The combinatorial atlas is a K562 CRISPR activation dataset [6], pseudobulk-analysed here from the deposited count matrix with controls pooled, yielding 105 single and 131 scoreable double perturbations. Pseudobulk aggregation was used rather than per-cell modelling because cell-level tests treat cells as independent replicates [47], and existing cell-level association tests for pooled screens produce excess false positives [48]. Seventy held-out doubles from this atlas were used for the graph-prior comparison, within that model’s own split. Because the study analysed only publicly available data deposited by the original studies, recruited no human participants, collected no samples and accessed no identifiable information, ethics approval was not required.

### 2.2 Module assembly and selection

Regulon modules were assembled from CollecTRI [49] accessed through OmniPath [50], each comprising 40 genes with 39 or 40 perturbations. Co-response modules were built by clustering genes on measured co-response, each comprising 20 genes with 20 perturbations; cluster seeds were selected by summed absolute correlation to other module genes, which measures participation in a shared programme, rather than by a gene’s own response variance (Supplementary Note S1). Candidates were screened against three thresholds: at least 8 perturbations, at least 30 differentially expressed entries, and at least 8 scoreable folds, retaining 28 of 59. The 31 rejects failed on scoreable folds (28), differential-expression entries (26) and perturbation count (1), with most failing more than one. Four curated immunological modules were added: Th2_GATA3, TCR_signalosome and CD4_lineage_TFs, each a fixed regulator and target list taken from the immunological literature, and Cytokine_production, whose 28 genes are derived from the atlas as 10 cytokine and chemokine readouts and the 18 perturbations with the broadest and most cytokine-specific effect on them (Supplementary Note S1.5). Five of the passing co-response modules were reserved by a uniform random draw, made before any analysis was run and with the seed fixed to the date. They are reserved from the 27, not additional to them. A module supports an informative comparison when the regularised linear map exceeds the 95th percentile of that module’s own random-structure null. Results at the 99th percentile threshold are reported as part of the sensitivity analysis. That threshold leaves seven modules, on which the searched structure clears the linear map under the interval rule on 3. TCR_signalosome is not among the seven, so the only module there carrying the four named sources is the primary one, on which none of them exceeds the linear map.

### 2.3 Model class and fitting

The model class is a bounded sum-of-products grammar over signed edges with sigmoid gates, which places the formalism between Boolean logic models [21,22] and continuous rate equations. The production entering a target gene *i* is

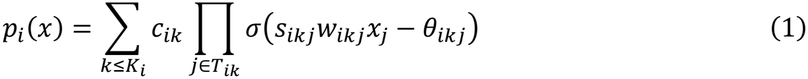

where *σ*(*z*) = 1 / (1 + exp(−*z*)), the sum runs over the *K*_*i*_ ≤ 3 product terms of the rule for gene *i* and the product over the regulators *j* in term *T*_*ik*_, of which there are at most three, so a target reads at most nine regulator slots. The gate sign *s*_*ikj*_ ∈ {+1, −1} is carried by the structure and is not fitted; the production scale *c*_*ik*_ ≥ 0 and the weight *w*_*ikj*_ ≥ 0 are magnitudes, and *θ*_*ikj*_ is a threshold; because an edge’s sign is fixed by the structure and only a non-negative magnitude is fitted, a sign cannot flip within a fit. A single term with the edge signs is the monotone default; a product of gates is a conjunction; a sum of terms is a disjunction; and a negative gate sign is a negation, which is what makes non-monotone logic such as exclusive disjunction representable. The state is treated as a log expression, so the predicted response is compared directly with the observed log_2_ fold change. A steady state is the fixed point *x*^*^ = *b* + *p*(*x*^*^) for a per-gene basal level *b*_*i*_ ≥ 0, obtained by damped iteration

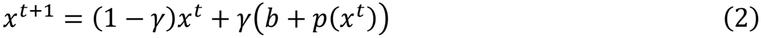

with damping *γ* = 0.5 from *x*^0^ = 0.1 at every gene, run for 100 iterations in the fitted path and for up to 400 iterations to a tolerance of 10^−7^ in the reference implementation. The solve is implemented in JAX [51] with automatic differentiation through the iteration itself [52,53]. An intervention do(*x*_*g*_ = *v*) [54] holds coordinate *g* at *v* at every iteration, and a prediction is the difference between the clamped and the unclamped fixed point,

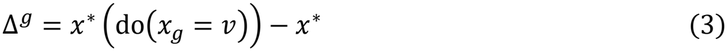

taking *v* = 0 for a CRISPR interference knockdown and *v* = 4, above the attainable basal range, for a CRISPR activation. A perturbation of a gene without outgoing edges therefore predicts identically zero at every readout. The backend recovers a known generating model with a Pearson correlation of 1.0 and reproduces a bistable toggle. Writing *y*_*pg*_ for the observed response of gene *g* to perturbation *p*, Δ_*pg*_ for the corresponding prediction, *m*_*pg*_ ∈ {0, 1} for the measured entries and *d*_*pg*_ for the differential-expression indicator, equal to *m*_*pg*_ when |*y*_*pg*_| ≥ *τ* and to zero otherwise at *τ* = 0.5, and setting entry weights *ω*_*pg*_ = *m*_*pg*_ (1 + *α d*_*pg*_), the fitted objective is

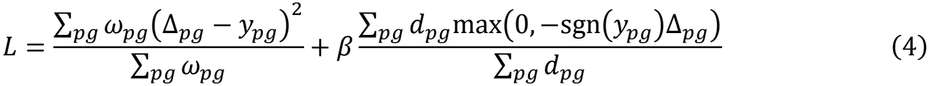

with *α* = 4, so a measured differentially expressed entry carries five times the weight of a measured entry that is not, and *β* = 0.5; each denominator is floored at one so that a module carrying no entry of the relevant kind remains defined. The second term is a wrong-direction hinge, charging nothing when a prediction carries the observed sign and charging its magnitude when it does not, and it is applied only on differentially expressed entries. The free parameters are the *n* basal levels, together with one production scale and three weight-and-threshold pairs for each of the T product terms, giving *n + 7T* parameters subject to 0 ≤ *b* ≤ 3, 0 ≤ *c* ≤ 8, 0 ≤ *w* ≤ 8, and −6 ≤ *θ* ≤ 6. Fitting is done with L-BFGS-B [55] within those bounds from four uniform random starts at 250 iterations per fit, retaining the lowest-loss start; the diagnostic gate inside the repair loop takes eight starts at 300 iterations.

### 2.4 Structure sources and baselines

Language-model proposals were generated in a propose-fit-diagnose-and-repair loop. The proposal call receives a gene list and a one-sentence context; response measurements enter through the repair step, which is supplied with a structured summary of residuals whose direction the best-fit parameterisation cannot recover. Structures are schema-validated with a parse-and-retry path; the prompts, decoding parameters, handling of reasoning-field output, and repair-loop schema are provided in Supplementary Note S4. The primary model is claude-opus-4-8, and the panel comprises gpt-oss-120b, nemotron-3-ultra-550b-a55b, glm-5.2, claude-sonnet-5 and claude-opus-4-8, accessed through a common OpenAI-compatible interface with identical prompts. Canonical immunological structures were manually specified for each curated module based on established regulatory relationships. This is the only structure source whose edges predate these data and, therefore, the only one independent of the held-out folds by construction. The language-model proposal is repaired against residuals computed over the entire module, and both algorithmic sources infer their edges from the full response matrix, so all three have seen the held-out perturbations at the point when their structure was fixed. Where that matters for a reported count, the algorithmic sources are additionally run with the edge set inferred separately within each fold’s training rows. Random structures were drawn at 5, 10, 16, 30 and 50 edges, with 200 draws at each size, and every source is compared against the band nearest its own size, since expected score varies with structure size. The null reported beside the searched structure is drawn separately at that structure’s own edge count, over 300 draws. Non-structural baselines are not assigned a percentile. Seven causal structure learning methods were considered for this comparison. Five of them, GIES [36], DCDI [38], AVICI [39], Bicycle [40] and SDCD [41], estimate their scores from a population of observations within each intervention environment and cannot be applied to the primary atlas as deposited (Supplementary Note S2); GIES comes closest and still requires a non-singular covariance, which one row per environment does not provide. The two that needed no such population were run: a mean-difference estimator, among the strongest empirical methods in the CausalBench evaluation [43], and GRNBoost2 [56], a per-target gradient-boosted regression over the response matrix, implemented against the arboreto specification. The structure search runs greedy forward-backwards selection over a 120-pair candidate pool ranked by marginal association, screening candidates at two folds and scoring the top 20 with the full objective, and then follows with simulated annealing [57], which draws moves from the entire edge space rather than from the pool. Measured annealing gains of 0.000 to 0.017 indicate that the candidate pool does not cap the search. The search was run from 20 seeds, with convergence assessed per module by the final-seed gain relative to a threshold of 0.005. It evaluates approximately 13,000 structures per module, and its objective is leave-one-out, matching the reported protocol; only the fit budget differs between search and reporting. The selected structure is rescored under the protocol applied to every other source.

In a nested variant of the search, the structure is selected on an inner split of perturbations and scored on an outer split that the selection never scored against, following standard practice for unbiased performance estimation under model selection [31,32]. The greedy phase draws from a candidate pool ranked by marginal association, and two rankings are reported: one over all perturbations and one over inner rows alone; the latter leaves the pool and the scoring blind to the outer split. Outer splits hold 3 to 12 perturbations (median 7), of which 1 to 8 carry a differentially expressed gene (median 3.5), giving 47 scoreable outer folds in total. When this arm is compared against the linear map, both arms are restricted to the same outer folds. The non-structural baselines on the primary atlas were ridge regression, which provides the regularised linear map and is specified in full below; the mean of the training perturbations; and a no-change predictor. On the combinatorial atlas, the baselines were the mean of singles, the sum of singles, a trained additive model and a fitted-additive arm that observes the double on which it is scored.

The regularised linear map is the comparator against which every structure source is measured. Within a module of *n*_*g*_ measured genes and *n*_*p*_ perturbations, each perturbation is identified with the gene it targets, so the perturbation set is a subset of the gene set. For the fold holding out perturbation *i*, let *Y* be the (*n*_*p*_ − 1) × *n*_*g*_ matrix of training rows, *Y*_*qg*_ being the observed log_2_ fold change of gene *g* under the *q*-th training perturbation. A perturbation *p* is represented not by its own response row but by the column of gene *p* across the training perturbations,

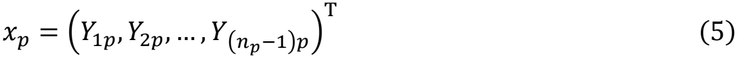

that is, by how gene *p* behaves as a readout under each training perturbation. Stacking *x*_*q*_ over the training perturbations *q* gives the design matrix *X*, of size (*n*_*p*_ − 1) × (*n*_*p*_ − 1), which is the submatrix of *Y* on the perturbed-gene columns, transposed. The fitted map and the prediction for the held-out perturbation are

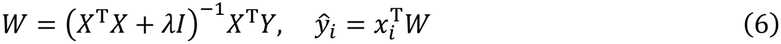

with the ridge penalty [46] fixed at *λ* = 1 and not tuned, so no fold’s score informs the amount of regularisation. The held-out row *y*_*i*_ enters neither term: *X* and *Y* are assembled from training rows alone, and entry *q* of the feature vector *x*_*i*_ is *Y*_*qi*_, the response of gene *i* under the *q*-th training perturbation, which is a training measurement. A one-hot design over perturbed genes was not used, because under it the coefficient of a perturbation absent from the training rows is unidentified and its prediction shrinks to the intercept; the response-signature design instead places a held-out perturbation on the response manifold the training perturbations span, so a perturbation never knocked down in training still receives a non-trivial prediction. Where the map is rank-truncated, its coefficients are projected onto the leading right singular subspace of the fitted training responses,

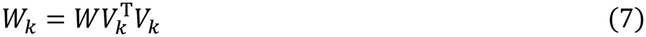

where *V*_*k*_ is the *k* × *n*_*g*_ matrix whose rows are the leading *k* right singular vectors of *XW*, so that *V*_*k*_^T^ *V*_*k*_ is the orthogonal projector onto their span. The truncation is the rank-constrained minimiser of the same squared error rather than an independent decomposition of *Y*. The rank is taken per fold as the ceiling of the effective rank of the training rows alone, as defined by equation (9), so no fold’s own response informs the rank used to predict it; fixed ranks are reported alongside as a descriptive sweep.

### 2.5 Evaluation and statistical analysis

Models were evaluated in leave-one-perturbation-out folds. A fold is scoreable when the held-out perturbation carries at least one differentially expressed gene at a false discovery rate of 0.10 [58]. The metric is held-out differential-expression overlap (DE-overlap): for each scoreable fold, the Jaccard index between the model’s top-ranked genes by absolute predicted magnitude and that perturbation’s observed differentially expressed set, taking as many predicted genes as that set contains.

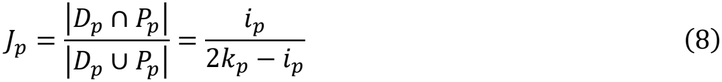

where *D*_*p*_ is the observed differentially expressed set for fold *p, k*_*p*_ = |*D*_*p*_|, *P*_*p*_ the *k*_*p*_ genes of largest absolute predicted magnitude and *i*_*p*_ = |*D*_*p*_ ∩ *P*_*p*_|; the second form follows because |*P*_*p*_| = *k*_*p*_, and it shows that the metric is a monotone function of the intersection alone, reaching 1 only on an exact set match and 1/3 when half the set is recovered. Ties are resolved by taking every gene whose magnitude strictly exceeds the *k*_*p*_-th largest, drawing the remainder uniformly without replacement from those tied at it, and averaging *J*_*p*_ over 64 such draws, with the draw seeded from the prediction so that the metric stays deterministic.

The cut is therefore the fold’s own differential-expression count rather than a fixed *k*, and it averages 1.00 to 6.50 genes across the informative modules (median 2.95), so a per-fold value is coarse on the sparsest modules, and only the fold average is informative. This metric was chosen in preference to overall correlation because correlation across all genes is dominated by the many near-zero entries where a mean predictor trivially succeeds [15]. Random tie-breaking is needed because a structure predicting identically zero produces a single tie spanning the module, and deterministic tie-breaking would award it whichever genes sort first, in proportion to its sparsity. Advantage is established by a paired bootstrap over folds [59], taking the mean of within-fold differences across 10,000 resamples and declaring an advantage only when the interval’s lower bound exceeds zero. Unpaired comparison of independently bootstrapped intervals discards the pairing the design provides, and since perturbations differ substantially in predictability, between-fold variance dominates the comparison. Counts are reported with their denominators and fold counts rather than converted to rates, and no interval is claimed from a per-module comparison resting on a median of 3.5 scoreable folds; the fold-level pooled estimate is reported instead where an interval is needed.

### 2.6 Null constructions and permutation scheme

Three null references are distinguished, and they are not interchangeable. The first is the random-structure distribution, formed by independently drawn structures at matched edge count scored under the same protocol, which estimates the score of a single random structure. The second is the maximum-over-search-size distribution, the distribution of the maximum of *M* draws, where *M* is the number of structures evaluated at the full objective; it estimates the contribution of selection alone under an independence assumption that the search does not satisfy. The third is a permuted-data search, in which the same search procedure is applied to data with the perturbation-to-response pairing destroyed, at the same budget; it estimates what the procedure as a whole produces in the absence of signal [33–35]. A searched structure is judged against the third reference. The first understates the null in proportion to search size [30–32], and increasing its sample does not help, since it estimates a different quantity. For the permuted-data search, response matrix rows are permuted together with the differential-expression mask, so that each mask travels with the row from which it was computed. Structure-space size, search budget, metric behaviour and fold structure are unchanged, and only the correspondence between intervention and response is removed. The permuted search was run with 3 and 20 seeds on the identical permuted dataset.

### 2.7 Identifiability diagnostics

Identifiability diagnostics were computed on the column-centred perturbation-by-gene response matrix, formed by subtracting each gene’s mean across perturbations. Writing *λ*_1_ ≥ *λ*_2_ ≥ … for the squared singular values of that matrix, the effective rank is their participation ratio

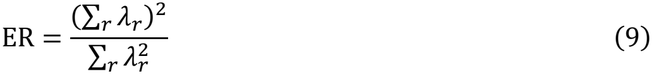

which runs from 1, when every perturbation moves the transcriptome along a single direction, up to the number of perturbations *n*_*p*_, and which is also reported divided by *n*_*p*_ as a normalised effective rank. This is a real-valued measure of effective dimensionality in the sense of [60], computed as a participation ratio rather than as the exponential of the spectral entropy. The next two diagnostics are the leading principal component fraction and the ratio of perturbation-specific to shared variance [16],

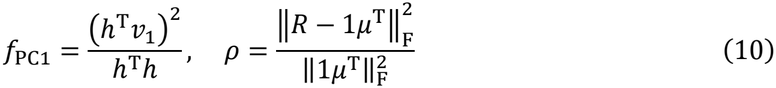

where *h* is a held-out response centred on the training mean and *v*_1_ the leading right singular vector of the centred training rows, *f*_PC1_ being averaged over leave-one-perturbation-out folds; and where *R* is the response matrix, *μ* the mean response across perturbations and 1 a column of ones, so that the numerator of *ρ* is the perturbation-specific energy and its denominator the shared energy. Two further diagnostics are read off the search trace rather than the raw matrix: the structure-equivalence width, the spread of held-out scores among structures within 5% of the best training loss, and per-edge sign stability across that class, an edge counting as stable when at least 90% of the class agrees on its sign. The response matrix is built from all effect sizes, with the differential-expression threshold entering only in mask construction, so the diagnostics are invariant to it.

### 2.8 Generator calibration

The generator families comprised four structural topology families (uniform, hub, scale-free and modular) at densities from 12 to 84 edges; a structural-plus-shared-component family at mixing weights from 0.5 to 8, in which the shared term is mixed per perturbation as a scaled low-rank component; and a structureless low-rank-plus-noise family at ranks 1 to 4 and 6. Structural families were simulated with an extended form of the SERGIO framework [61]. All families pass through the same fitting, simulation, and acceptance path, and a generator is accepted when it falls within 15% relative error in effective rank and within 0.05 absolute error in the leading-PC fraction. One 11-gene module cannot accommodate 48 edges under the sweep’s ceiling of three edges per gene (which allows at most 33 edges) and was therefore run with 19 edges to preserve the sweep’s edges-per-gene ratio.

### 2.9 Residual decomposition

Each held-out response and each prediction is projected away from the leading right singular vector of that fold’s training responses, so the subspace never observes the response it decomposes. The residual null is recomputed in residual space from 200 random structures. A single leading component removes between 3.5% and 48.5% of differential-expression mass depending on the module, so residual scores are not pooled across modules without that fraction attached, and modules losing too little mass are excluded because the comparison then reproduces the primary metric.

### 2.10 Proposer arms

Five proposer arms were compared: A1, the unchanged prompt; A2, gene symbols replaced by randomised aliases redrawn per seed; A3, the perturbation-to-response pairing permuted; A4, both alterations together; and A5, the unchanged prompt with a bounded description of training responses placed in it before the first structure is emitted, comprising the ten perturbations moving the module most, the ten most responsive genes and the twenty strongest signed effects, all computed from training perturbations only. Alias prompts were audited for residual gene identity. Arms are compared by the count of between-arm structure-agreement pairs falling below their own module’s within-arm replicate median, rather than by ratios of means, since the within-arm replicate distribution on the primary module spans 0.196 to 0.391 across the ten seed pairs of the five-seed run.

### 2.11 Graph-prior comparator

The graph-prior comparator was GEARS (graph-enhanced gene activation and repression simulator) [11], run with cell-gears 0.1.2, torch 2.1.0, CUDA 12.1, and torch_geometric 2.5.3, with scipy and pandas pinned to compatible versions. It was trained for 60 epochs with default hyperparameters and evaluated within its own atlas and split. On the combinatorial atlas, the overlap metric is a top-50 overlap: the number of genes common to the 50 with the largest absolute predicted change and the 50 with the largest absolute observed change, divided by 50. It is not restricted to a differentially expressed set and is not the Jaccard index used on the primary atlas, so scores from the two atlases are not compared. Mean squared error is reported alongside it.

### 2.12 Computation

The structure search was run on CPU; GPU resources were used for the graph-prior comparator. The primary atlas is used in its deposited form as differential-expression summary statistics [62], with the underlying sequencing data in Gene Expression Omnibus [63]; the combinatorial atlas is used as the filtered count matrix deposited there [64]. The analysis code, the per-module response matrices it reads, the pseudobulked combinatorial matrix and every result file underlying the tables and figures are archived at Zenodo [65]. The code was written with the assistance of Claude (Anthropic) to the authors’ specifications and was reviewed by the authors.

## 3. Results

### 3.1 Comparator design and effective sample size

Each structure source supplies an edge set and nothing else. Every edge set is compiled into the same bounded sum-of-products grammar, fitted through the same damped fixed-point solver at the same optimiser budget, and scored on the same leave-one-perturbation-out folds using held-out DE-overlap with a paired bootstrap over folds [59] (Fig. 1a). An advantage over a baseline is declared only when the lower bound of the paired interval on the fold-level difference exceeds zero.

**Fig 1.**
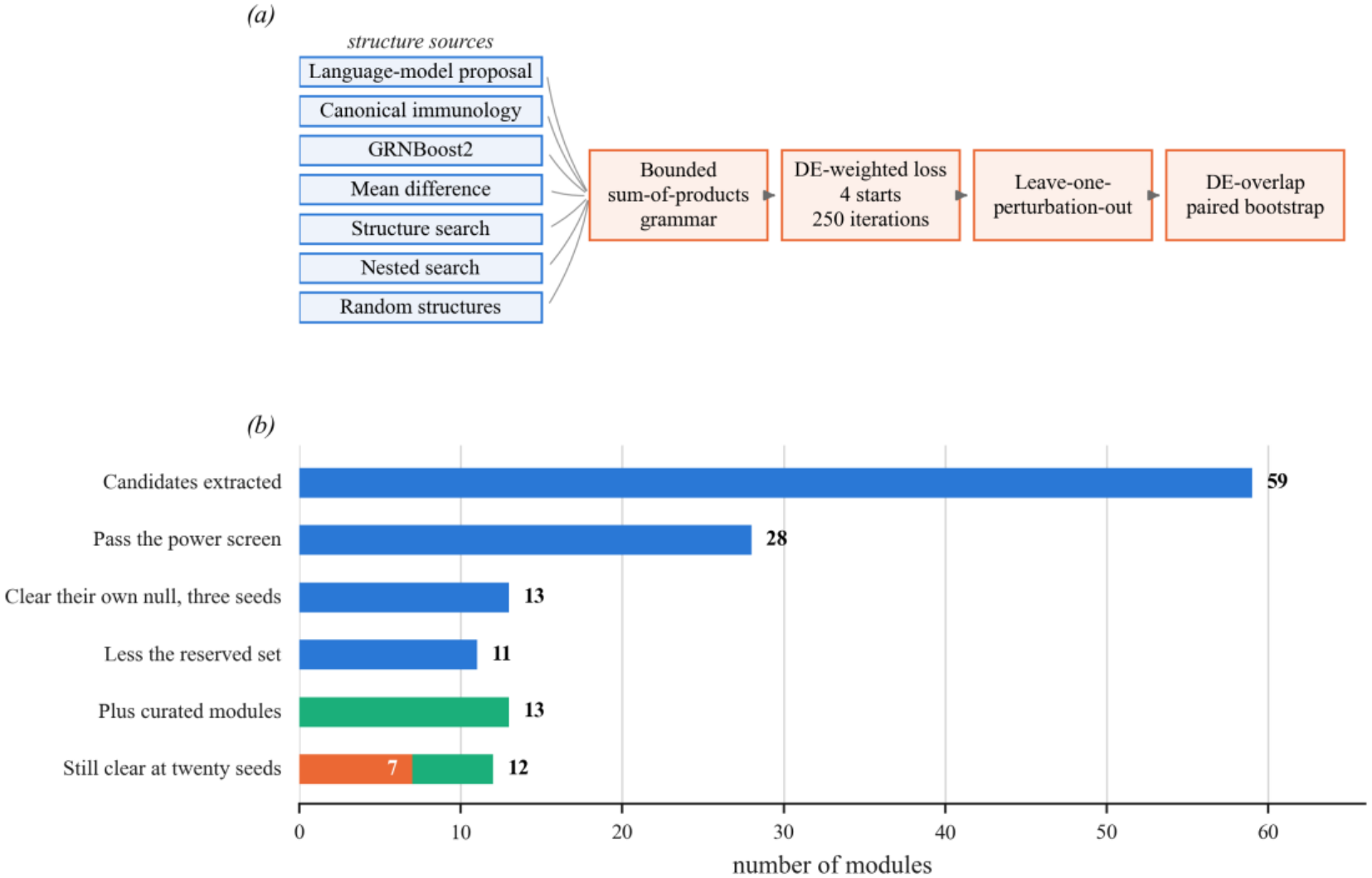
Comparator design and module selection. (a) Every structure source supplies an edge set, which is compiled into the same bounded sum-of-products grammar, fitted with the same differential-expression-weighted objective at four restarts of 250 iterations, and scored on the same leave-one-perturbation-out protocol. Only the origin of the edges varies. An arm is credited with an advantage only where its paired bootstrap interval, evaluated against the regularised linear map, excludes zero. (b) Module selection, in the order the screens were applied: 59 candidates extracted from the atlas by two assembly procedures, 28 passing the pre-set power screen, 13 on which the linear arm clears its own 95th-percentile random-structure null at three search seeds, 11 after setting aside the 2 of those that fall in the 5-module reserved set, 13 once the two curated modules that clear the same screen are added, and 12 still clearing it when the search runs to twenty seeds. The highlighted segment marks the 7 of those 12 that also clear a 99th-percentile null.

Modules were assembled using two independent procedures: transcription-factor regulons drawn from a curated interaction resource [49] and data-driven co-response clustering, and then screened by perturbation count, differential-expression content, and scoreable fold count. Of 59 candidates, 28 passed (10 of 40 regulon candidates, 18 of 19 co-response candidates; Supplementary Table S1 and Fig. S3); four curated immunological modules were added, and five of the passing co-response modules were drawn before any of them ran and set aside, leaving 27 in the main comparison (Fig. 1b). The pass rate differs sharply by assembly method. A module defined by a transcription factor’s annotated regulon frequently does not carry enough differential expression to evaluate, whereas a module defined by clustering genes on measured co-response almost always does. This is consistent with the atlas’s structure residing in shared response programmes rather than in annotated regulatory neighbourhoods, as described in Section 3.5. The screen involves no fitted model, so the difference does not depend on any source of structure. On 14 of the 27 modules, the regularised linear map does not exceed the 95th percentile of that module’s own random-structure null, and a structural source exceeding such a comparator establishes nothing. One further module, coresponse_KIF20A, cleared the null at three seeds but not at twenty, where the search selects nine edges rather than eight: its linear arm scores 0.0996 against a 95th percentile of 0.1073 (Supplementary Tables S1 and S2), and a no-change predictor scores 0.1149. Twelve modules support an informative comparison.

### 3.2 No structure source outperforms a regularised linear map

Table 1 presents a comparison of the primary module, a 28-gene cytokine-production module at 8 h stimulation with 28 perturbations, 109 differentially expressed entries at a false discovery rate of 0.10 [58], and 19 folds with at least one differentially expressed gene. Canonical immunological structure compiled into this grammar scores 0.1211 against the null for its own size, 0.1092 at 16 edges, and the language-model proposal, carrying 50 edges in this module, scores 0.2513 below the linear map across all folds.

**Table 1.** Held-out DE-overlap on the primary module.

| **Source** | **Edges** | **DE-overlap [95% CI]** | **Δ vs linear [95% CI]** | **Advantage** |
|---|---|---|---|---|
| Regularised linear map | n/a | 0.4451 [0.3280, 0.5716] | reference | n/a |
| Mean of training perturbations | n/a | 0.3712 [0.2626, 0.4899] | −0.0739 [−0.2555, +0.1055] | no |
| Searched structure | 8 | 0.3111 [0.1840, 0.4658] | −0.1340 [−0.2593, +0.0272] | no |
| Mean difference | 30 | 0.2468 [0.1530, 0.3529] | −0.1983 [−0.3532, −0.0646] | no |
| Language-model proposal | 50 | 0.1939 [0.1255, 0.2659] | −0.2513 [−0.3993, −0.1185] | no |
| No change | n/a | 0.1252 [0.0958, 0.1549] | −0.3199 [−0.4549, −0.1967] | no |
| Canonical immunology | 16 | 0.1211 [0.0734, 0.1768] | −0.3241 [−0.4610, −0.2020] | no |
| GRNBoost2 | 30 | 0.1113 [0.0767, 0.1449] | −0.3338 [−0.4717, −0.2080] | no |

Intervals are from a paired bootstrap across folds with 10,000 resamples. The random-structure null comprises 300 draws at the searched structure’s edge count (mean 0.1078), and each other source is placed against a band drawn at its own edge count. The searched structure is the one selected at the reported twenty-seed budget, and the language-model row is the single structure that the proposer returned in this comparator run; the multi-seed panel and the prompt arms are reported separately in Section 3.7 and Supplementary Table S5. CI, confidence interval.

Four further structure sources, a language-model proposer, canonical immunology, GRNBoost2 and a mean-difference estimator, are carried by two of the twelve informative modules. With edge sets inferred once over the whole module, three of the four score below the linear map, and the mean-difference estimator exceeds it on one, scoring 0.4377 against 0.3929 on TCR_signalosome. Both algorithmic sources infer their edges from the response matrix, so where that inference is performed determines whether the edge set has seen the perturbation it is scored on. Inferred within each fold’s training rows instead of once over the whole module, the mean-difference estimator no longer exceeds the linear map (Table 2).

**Table 2.** The two algorithmic structure sources: the edge set inferred over the whole module and per fold.

| **Module** | **Source** | **Edges from all rows** | **Edges per fold** | **Linear** | **Per-fold Δ vs linear [95% CI]** |
|---|---|---|---|---|---|
| TCR_signalosome | Mean difference | 0.4377 | 0.2570 | 0.3929 | −0.1359 [−0.2102, −0.0637] |
| TCR_signalosome | GRNBoost2 | 0.2286 | 0.2633 | 0.3929 | −0.1295 [−0.1941, −0.0639] |
| Cytokine_production | Mean difference | 0.2468 | 0.1058 | 0.4451 | −0.3393 [−0.4750, −0.2173] |
| Cytokine_production | GRNBoost2 | 0.1113 | 0.1029 | 0.4451 | −0.3423 [−0.4782, −0.2199] |

Intervals are from a paired bootstrap across folds with 10,000 resamples.

With the edge set inferred within each fold, no source exceeds the linear map on either module (Fig. 2), and every source-module pair falls below it with an interval excluding zero. Choosing the edge set with sight of the scored response is worth 0.1807 on TCR_signalosome, four times the apparent margin over the linear map. Of the four sources, only the canonical immunological structure is independent of these data by construction, its edges predating them entirely; the language-model proposal is fitted and repaired against residuals computed over the whole module, so it, too, has seen the held-out perturbations at proposal time. The mean-difference estimator is included because it is among the strongest empirical methods in the CausalBench interventional benchmark [43], and GRNBoost2 [56] because it underlies widely used regulatory inference pipelines [66].

**Fig 2.**
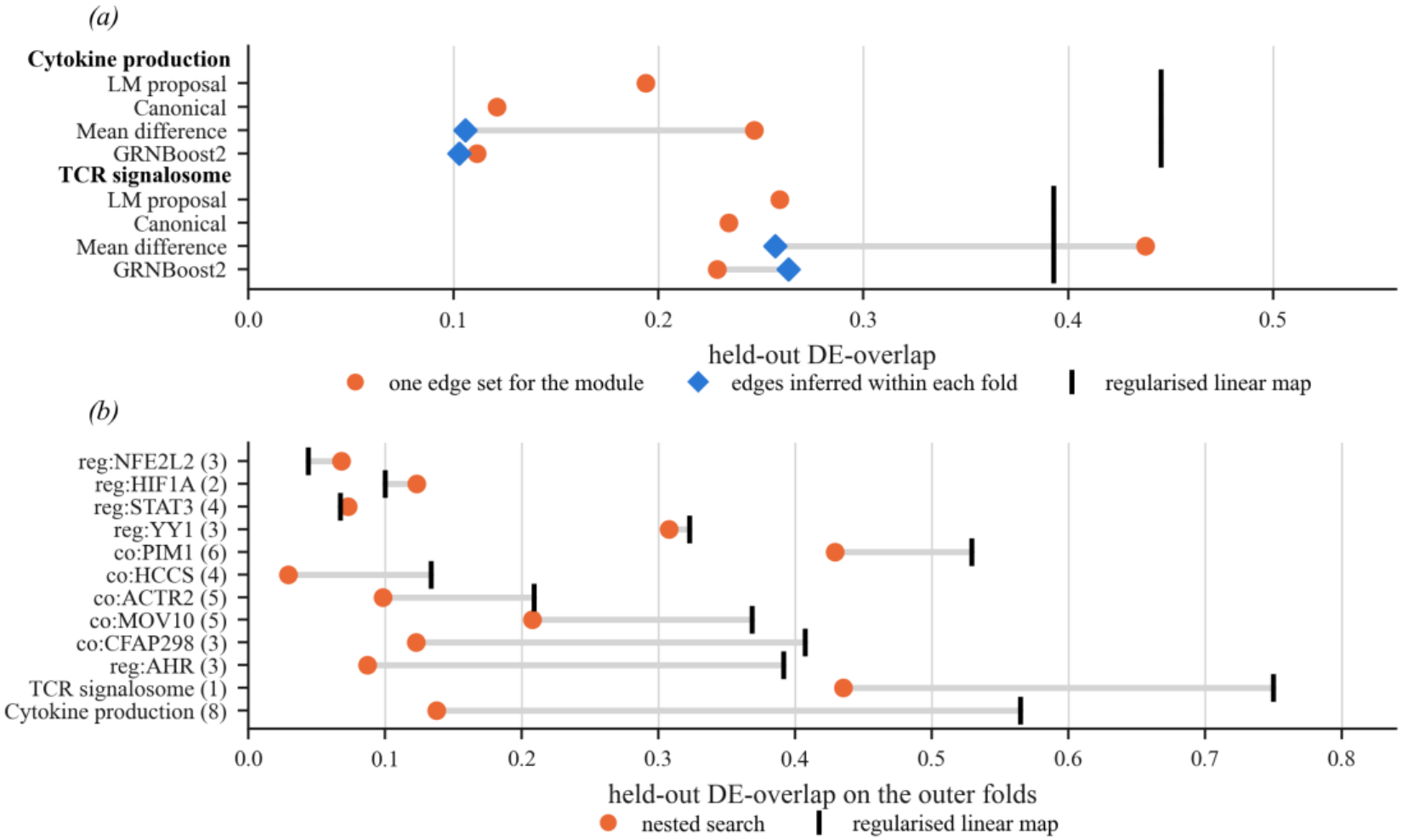
No structure source outperforms a regularised linear map. Held-out DE-overlap; a vertical tick marks the regularised linear map in both panels. (a) The four named structure sources on the two curated modules that clear the null screen. One series gives the score with the edge set chosen once over the whole module; the other gives the same source re-scored with its edges inferred inside each training fold. Only the mean-difference and GRNBoost2 sources can be re-inferred this way, since the language-model proposal and the canonical structure are fixed before any fit; the canonical edges are taken from the literature and are therefore independent of these data. (b) The nested search against the linear map on the outer folds its selection never scored, one row per informative module with that module’s scoreable outer-fold count in brackets. The pooled difference over all 47 outer folds, paired fold by fold, is reported in the text with its 95% bootstrap interval.

A nested variant of the structure search selects on an inner split of perturbations and is scored on an outer split that its selection never scored against [31]. With both arms restricted to those outer folds, it exceeds the linear map on 3 of 12 modules, on a median of 3.5 scoreable folds per module, and no interval is claimed from any single module. Pooling the folds supports an interval: across all 47 outer folds from the twelve modules, paired fold by fold, the nested search scores 0.1655 below the linear map, with an interval of [−0.2700, −0.0720] that lies entirely below zero.

Two features of the scoring and the search affect this estimate in opposite directions. A prediction in this model class moves the clamped gene more than anything downstream of it, while the observed data drops the on-target effect, so the structural arm spends one of its ranked slots on a gene that cannot score; the dense baselines, predicting from training rows whose self entries are zero, rarely do. Separately, the candidate pool from which the nested search draws its greedy moves is ranked by marginal association over every perturbation, including the outer ones. However, the outer folds never enter the scoring. Recomputed over the same 47 folds, striking the clamped gene from every arm’s ranking gives −0.1504 [−0.2524, −0.0601], and re-running the nested search on a pool ranked from inner rows alone gives −0.1771 [−0.2785, −0.0872]. All three intervals exclude zero, spanning 0.1504 to 0.1771. The near-optimal structure class shows why fitting the data does not predict it. In the primary module, 107 structures lie within 5% of the best training loss, and their held-out scores range from 0.188 to 0.304. Of the 50 distinct edges in that class, 84% have a determined sign; the remainder flip between activation and repression across equally good fits.

### 3.3 A structure search exceeds the baseline on data with the signal destroyed

A search permitted to select structures using the held-out folds it is then scored on is an in-sample search rather than a model. It shows how far selection on the scored folds can carry a structure in this grammar. Converged over 20 seeds (Supplementary Fig. S2), it exceeds the linear map on 11 of 12 modules by point estimate, 5 of 12 under the paired interval rule, and exceeds its own random-structure null on 12 of 12. Its median separation from the nested out-of-fold arm is 0.2077. Gain from the final seed falls below 0.005 in 13 of 13 modules, with a median of +0.0008 and a maximum of +0.0045; the last seed contributes a median of 1.1% of the total climb. The curve flattens late: regulon_HIF1A reaches 0.4177 at five seeds and 0.4558 at twenty. The identical search, at the same budget over the same structure space, is applied to data whose perturbation-to-response pairing has been destroyed by permuting response matrix rows together with the differential-expression mask [33,34]. Every mechanism by which selection can produce an advantage survives this permutation; only the correspondence between intervention and response is removed (Section 2.6; Table 3).

**Table 3.** The identical search on real and permuted data, at twenty search seeds.

| **Module** | **Linear** | **Real, 20 seeds** | **Permuted, 3** | **Permuted, 20** | **Ratio at 20** |
|---|---|---|---|---|---|
| coresponse_ACTR2 | 0.1936 | 0.3388 | 0.3957 | 0.4411* | 1.30 |
| coresponse_PIM1 | 0.3350 | 0.4215 | 0.4623 | 0.4685* | 1.11 |
| TCR_signalosome | 0.3929 | 0.4590 | 0.4646 | 0.5042* | 1.10 |
| coresponse_MOV10 | 0.1973 | 0.3339 | 0.3374 | 0.3394* | 1.02 |
| regulon_STAT3 | 0.1726 | 0.2476 | 0.2418 | 0.2429 | 0.98 |
| regulon_YY1 | 0.1066 | 0.2536 | 0.1861 | 0.2243 | 0.88 |
| Cytokine_production | 0.4451 | 0.3111 | 0.2730 | 0.2730 | 0.88 |
| coresponse_CFAP298 | 0.1618 | 0.4808 | 0.3916 | 0.3922 | 0.82 |
| coresponse_HCCS | 0.1284 | 0.3764 | 0.2902 | 0.3007 | 0.80 |
| regulon_AHR | 0.1975 | 0.4123 | 0.3193 | 0.3193 | 0.77 |
| regulon_HIF1A | 0.0857 | 0.4558 | 0.3171 | 0.3184 | 0.70 |
| regulon_NFE2L2 | 0.0925 | 0.3424 | 0.2095 | 0.2095 | 0.61 |

The permuted arm was run with both 3 and 20 seeds. Modules where the permuted search scores higher than the real one are marked with an asterisk.

The permuted search exceeds the regularised linear map on 11 of 12 modules, reaches a median of 88% of the real search’s score at matched budget, and scores higher than the real search on four modules (Fig. 3a). The real search exceeds the permuted search on 8 of 12. The comparison is insensitive to search budget: with three seeds, the permuted arm reaches a median score of 85% of the real search’s score, and the count of modules is unchanged (Table 3).

**Fig 3.**
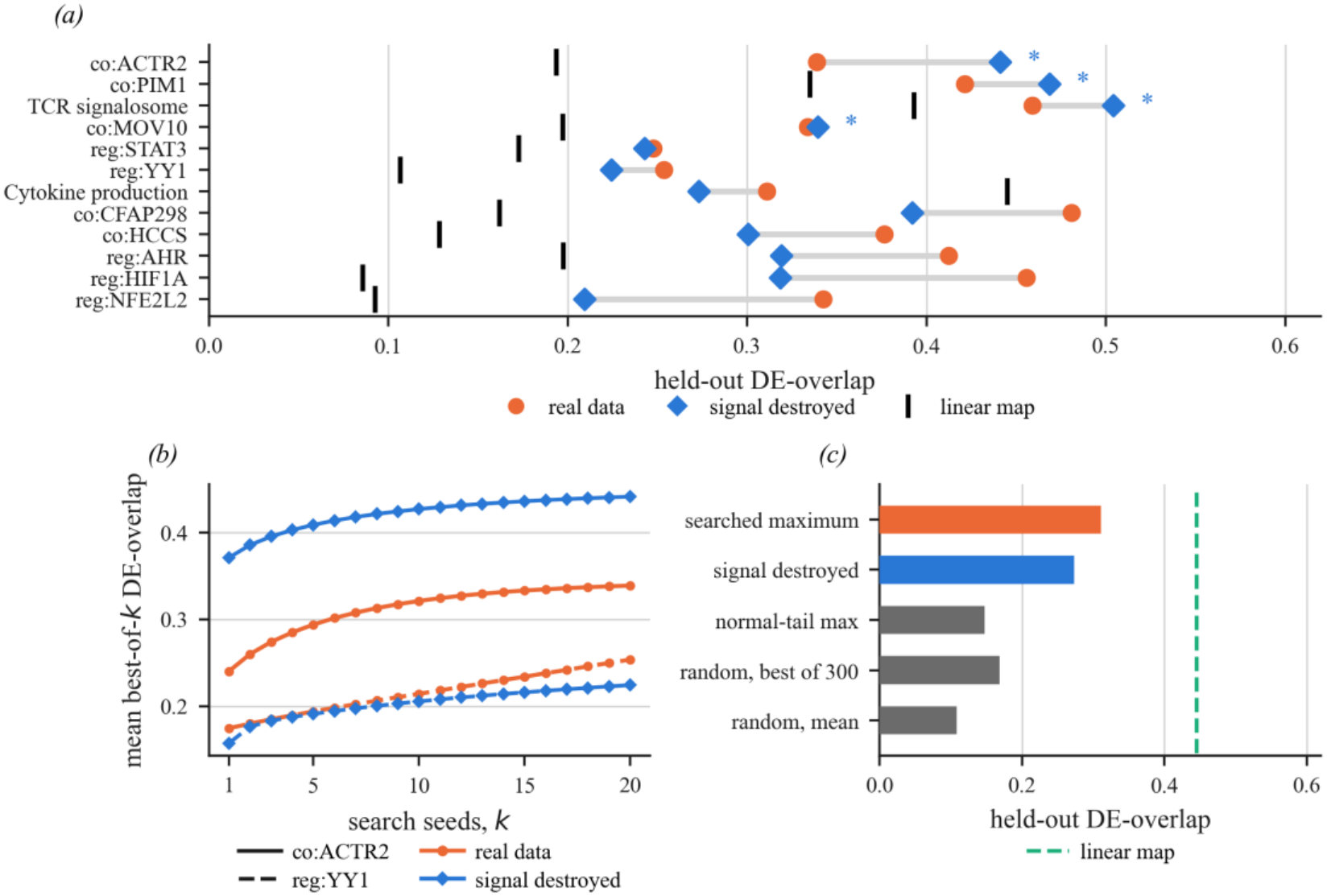
Selection accounts for the apparent advantage of a searched structure. (a) The searched arm on real data against the same search run on data whose perturbation response has been permuted, at a matched budget of twenty seeds, with the linear map as reference and modules ordered by the ratio of the two. An asterisk marks the four modules where the signal-free search scores higher than the real one. (b) Mean best-of-*k* held-out score against the number of search seeds, for the module with the largest such ratio and one at the median of it. Series carry the same meaning as in (a); the two modules are separated by line style. (c) Five references for the one searched number on the primary module: the mean and the observed best of 300 random structures, the normal-tail maximum-of-*M* order statistic over the number of structures the search evaluates, the same search with the signal destroyed, and the searched maximum itself, against the regularised linear map. The normal-tail estimate falls below the observed best of 300, so the parametric reference understates the selection it is meant to capture, and the comparison against it is conservative.

The two arms differ in how quickly they saturate. For three modules, the additional seventeen seeds leave the permuted score unchanged to four decimal places, and for four more, they change it by less than 0.002. In contrast, the real search was still climbing at its fifth seed on eight of thirteen modules (Fig. 3b). This asymmetry is consistent with the signal being present but the score comparison not registering, and equally consistent with a lower achievable maximum being reached sooner; the present design does not separate the two. Selecting the best of approximately 13,000 structures on the folds used for scoring therefore accounts for most of the apparent advantage, and the quantity that search estimates is not a bound on what structure can recover. The conventional reference, the mean of a random-structure distribution, places this arm at 2.9 times chance on the primary module. The three candidate references diverge sharply (Fig. 3c), and the permutation is the only one matched in both procedure and structure size [33,34].

### 3.4 Sparsity does not account for the result

A prediction in this model class is the difference between clamped and unclamped fixed points. Hence, a perturbation of a gene with no outgoing edges predicts identically zero at every readout and scores at chance. A sparse structure’s score therefore mixes folds where it predicts with folds where it is silent, while a linear map predicts on every fold. Coverage, the proportion of scoreable folds whose perturbed gene carries an outgoing edge (Supplementary Fig. S1a), has a median of 0.47 across the 27 structures searched in the main comparison (range: 0.18 to 1.00), with 14 modules below 0.5. For searched structures, restricting the comparison to covered folds cannot be interpreted, because which folds are covered is itself an outcome of a selection that used those folds. For structures fixed before any fold was scored, the comparison is clean, and the language-model proposal leaves almost no folds uncovered: its structures cover 95% and 100% of scoreable folds on the two curated modules carrying them, and score below the linear map by 0.2097 and 0.1337 on exactly the folds where they do predict. The comparison was also made on the perturbation-specific residual, after removing the component the model class cannot express: each held-out response and each prediction was projected away from the leading right singular vector of that fold’s training responses (Section 2.9; Supplementary Fig. S1b). This isolates the quantity that Systema identifies as informative: response-specific to a perturbation rather than shared across perturbations [16]. Of the seven modules it was applied to, four cannot support the comparison: one loses only 3.5% of its differential-expression mass to the projection, so the residual reproduces the primary metric; two have a linear arm below their own residual null; one carries two folds. On the remaining three, no structural source clears the linear map under the interval rule, and every interval spans zero. The searched structure differs from the linear map by −0.0831 [−0.2626, +0.0700] on the primary module and by −0.0471 [−0.1338, +0.0355] and −0.1627 [−0.4694, +0.0726] on the other two; on those two an algorithmic source exceeds the linear map by point estimate, with differences of +0.1160 and +0.0108. The reason a linear map is difficult to beat here is apparent from its decomposition (Table 4). In the primary module, 78% of the linear baseline’s performance is achieved by predicting the mean training response, which is the regime in which the deep models benchmarked previously also failed to separate from the baselines [15,16].

**Table 4.**
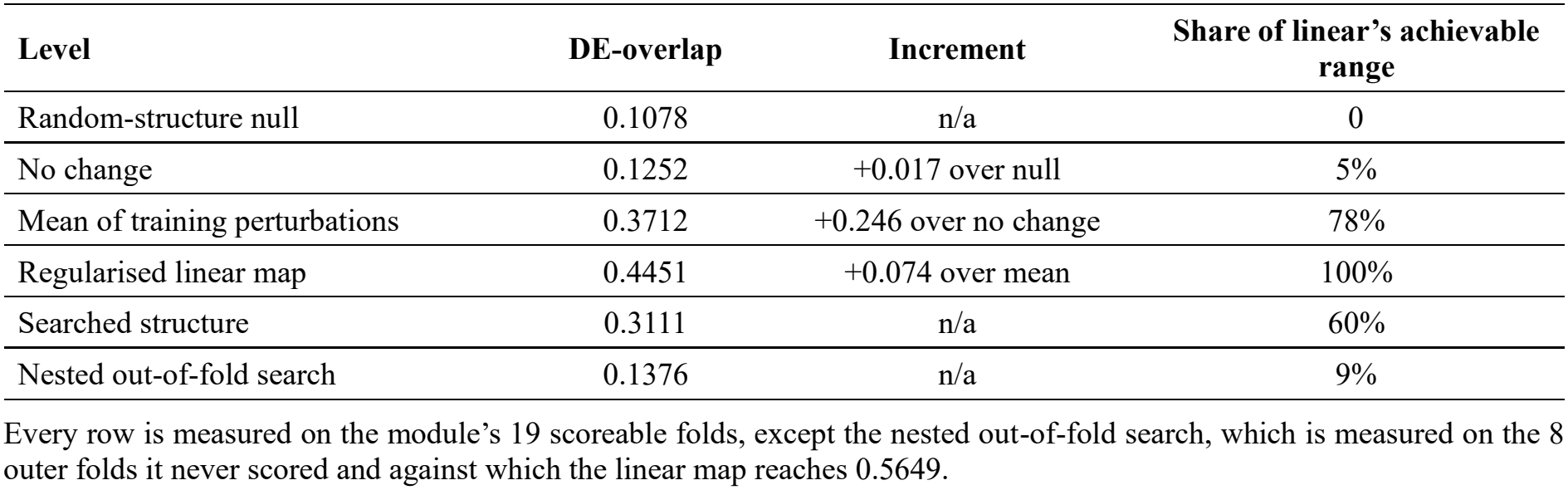
Decomposition of the primary module’s comparison against its random-structure null.

Supplying the shared response directly, as a fitted per-gene offset added to a structural model, places the offset arm above the linear map on 10 of 12 modules for the searched structure, 8 of 12 for the nested structure, and 2 of 12 for a structure found by searching permuted data. Every arm in that comparison is scored on each module’s full fold set, so the nested structure is scored on the inner folds its selection used as well as on the outer ones, and these are not the out-of-fold numbers reported above. The offset itself contributes little and does so almost independently of the structure it is added to (median lift +0.0057 on the nested arm, +0.0174 on the permuted arm, and −0.0608 on the searched arm, whose base is inflated by selection). What separates these arms is the structure each starts from rather than any interaction with the offset.

### 3.5 The atlas response matrix is low rank rather than sparse causal

The primary module has an effective rank [60] of 3.639 across 28 perturbations and a leading principal component fraction of 0.2758, both computed on the column-centred perturbation-by-gene response matrix. That matrix is 96.4% non-zero, so a low effective rank reports that responses resemble one another rather than that most are absent. Both diagnostics are invariant to the differential-expression threshold, which enters only in constructing the mask, and are identical to four decimal places across a twenty-five-fold threshold range. Generative processes were tested for their ability to reproduce this signature using a regulatory network simulator [61], accepting a generator within 15% relative error in effective rank and within 0.05 absolute error in the leading-PC fraction (Table 5).

**Table 5.** Generator calibration on the primary module.

| **Generator** | **Effective rank** | **Relative error** | **Leading PC** | **Absolute error** | **Verdict** |
|---|---|---|---|---|---|
| Real module | 3.639 | n/a | 0.2758 | n/a | reference |
| Structural, uniform, 12 edges | 12.309 | 238% | 0.0389 | 0.237 | reject |
| Structural, uniform, 24 edges | 12.025 | 231% | 0.0519 | 0.224 | reject |
| Structural, uniform, 48 edges | 10.274 | 182% | 0.0837 | 0.192 | reject |
| Structural, uniform, 84 edges | 10.968 | 201% | 0.0779 | 0.198 | reject |
| Structural, hub | 12.046 | 231% | 0.0445 | 0.231 | reject |
| Structural, scale-free | 12.433 | 242% | 0.0283 | 0.247 | reject |
| Structural, modular | 12.764 | 251% | 0.0284 | 0.247 | reject |
| Structural + shared, weight 2 | 4.511 | 24% | 0.1955 | 0.080 | reject |
| Structural + shared, weight 4 | 2.648 | 27% | 0.3151 | 0.039 | reject |
| Low rank + noise, rank 2 | 3.483 | 4.3% | 0.2779 | 0.002 | accept |
| Low rank + noise, rank 6 | 3.578 | 1.7% | 0.2749 | 0.0008 | accept |

Structural families were drawn with 48 edges unless otherwise noted, and all families followed the same fitting, simulation, and acceptance path.

Replicated across six further modules, a purely structural generator is rejected on every module at every density and in every topology family, while a structureless low-rank surrogate is accepted on all seven (Fig. 4a; Supplementary Table S4). On two modules, TCR_signalosome and coresponse_PIM1, a structural generator is accepted once a shared component four to eight times larger than the structural contribution is added, which is the component the grammar cannot express. Concentrating the out-degree does not move generators toward the real signature: across the six replication modules, the hub, scale-free, and modular families sit nearer the real value than the uniform family in some modules and further in others. Network topology does shape the distribution of perturbation effects in simulation [67], but not in a direction that reconciles a sparse causal generator with these data.

**Fig 4.**
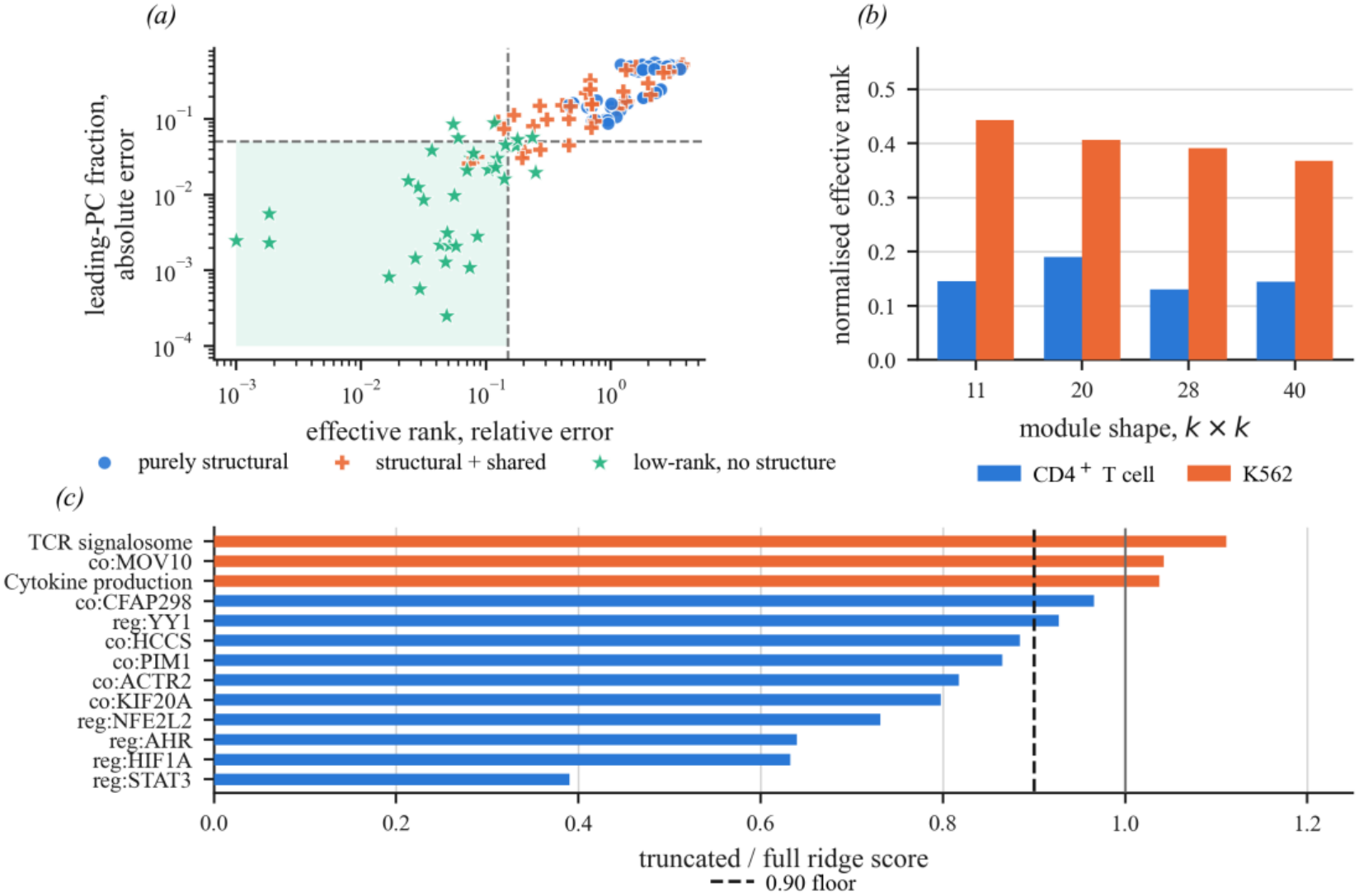
Low-rank structure and its limits. (a) Generator calibration: each point is one simulated variant, placed by how far its effective rank and leading-PC fraction fall from the values the atlas shows. The marker shape indicates the generator class, and the shaded box is the pre-set acceptance region. Both axes are logarithmic and are floored at 0.001 and 0.0001 respectively; one of the 127 variants has a smaller relative error than the first floor and is drawn on it. A purely structural generator reaches it on no module; the structureless low-rank surrogate reaches it throughout. (b) Normalised effective rank at matched module shape in the two atlases. The CD4+ T cell bar is the median over the modules of that shape; the K562 CRISPR activation bar is the mean over 200 shape-matched draws from that atlas. (c) Per-module ratio of the rank-truncated ridge to the full ridge on held-out folds, against the 0.90 floor set before the run. Three modules exceed 1.0.

The signature is stable across cell states, with a median normalised effective rank across 27 modules of 0.196 at rest, 0.182 at 8 h, and 0.184 at 48 h (Supplementary Table S3). It does not extend to a second atlas. Drawn at matched shapes with the readout set equal to the perturbed set over 200 draws each, the K562 CRISPR activation data [6] carry two to three times the normalised effective rank at every shape and between a tenth and a quarter of the leading-PC fraction (Table 6, Fig. 4b). These data differ in perturbation direction, cell type and processing pipeline. The comparison does not separate those contributions: the primary atlas effect sizes are model-based log fold changes from DESeq2 [68] with empirical Bayes shrinkage of the dispersion estimates, whereas the combinatorial matrix is a pseudobulk log ratio computed here, so part of the difference may reflect the estimator rather than the biology.

**Table 6.** Normalised effective rank at matched shape, two atlases.

| **Shape** | **CD4+ rank** | **CD4+ leading PC** | **K562 rank** | **K562 leading PC** |
|---|---|---|---|---|
| 11 × 11 | 0.145 | 0.654 | 0.443 | 0.066 |
| 20 × 20 | 0.190 | 0.208 | 0.407 | 0.055 |
| 28 × 28 | 0.130 | 0.276 | 0.391 | 0.045 |
| 40 × 40 | 0.145 | 0.159 | 0.368 | 0.038 |

Effective rank does not translate into the number of components required for prediction. A map truncated near each module’s effective rank recovers a median 0.865 of the full ridge map’s held-out score across 13 modules, below the 0.90 threshold for treating rank as a predictive bottleneck; the ridge nonetheless exceeds the truncated map on none of the 13 at interval level (Fig. 4c). The modules falling furthest short are the 40-perturbation regulons, which recover the ridge score only at rank 24 to 32; module source and perturbation count are perfectly aligned in this design and cannot be separated. On three modules, including the primary one, truncation improves held-out prediction (1.111, 1.043, 1.038). The participation ratio measures how concentrated the variance is, whereas DE-overlap ranks the leading genes; a component carrying little variance can still alter that ranking.

### 3.6 A graph-prior predictor also fails to outperform an additive baseline

GEARS [11] was trained in a pinned environment and evaluated inside its own atlas and split across 70 held-out double perturbations (Table 7). The fitted-additive arm observes the double it is scored on, whereas the mean-of-singles arm does not and has no fitted parameters; GEARS performs worse than the mean-of-singles arm on every metric, including the mean squared error that it optimises.

**Table 7.** GEARS against additive baselines on 70 held-out doubles.

| **Metric** | **GEARS** | **Fitted additive** | **Mean of singles** | **GEARS vs fitted additive** |
|---|---|---|---|---|
| Top-50 overlap (higher better) | 0.4426 | 0.7117 | 0.6949 | −0.2691 [−0.2989, −0.2377] |
| MSE, all genes (lower is better) | 0.00504 | 0.00123 | 0.00275 | −0.00381 [−0.00458, −0.00314] |
| MSE, top 20 DE (lower better) | 0.28169 | 0.04593 | 0.21405 | −0.23576 [−0.28268, −0.19298] |

Paired intervals against the fitted-additive arm, signed so that a negative value means GEARS does not beat that arm. On the two mean-squared-error rows, where a lower value is better, GEARS carries the higher error and is therefore the worse of the two. MSE, mean squared error.

Mean-of-singles does, however, read the measured profiles of the two constituent single perturbations. This model’s simulation split is constructed to withhold singles: of the 70 held-out doubles, only 15 have both singles in the training split, while 9 have both in the test split, 42 have one single in the test split, and 4 have one in the validation split. On those 55, the baseline holds measurements the model was never given. Restricted to the 15 like-for-like doubles, GEARS reaches 0.4733 against mean-of-singles at 0.7213, a paired difference of −0.2480 [−0.3120, −0.1880] against −0.2523 [−0.2814, −0.2211] over all 70. The gap is the same size where the baseline has no informational advantage, so the advantage is not what produces it. Tripling the training length leaves the comparison unchanged: the top-50 overlap is 0.4457 at 20 epochs and 0.4426 at 60. The direction reproduces published benchmarking on this atlas [15,17]. This atlas does not carry the low-rank signature, and an additive baseline wins on it regardless; the difficulty of beating simple baselines is therefore not downstream of low rank, and the two findings reported here are independent. On the same dataset under the standard additive split, a structural model fitted on all singles plus a subset of doubles reaches 0.4751 against a trained additive baseline’s 0.4974, a deficit of 0.0223 [−0.0382, −0.0087]. Stratifying by interaction character gives no advantage where mechanism should help most, with epistatic pairs at +0.0013 [−0.0147, +0.0147] (*n* = 15) and suppressive pairs at −0.0424 [−0.0909, −0.0036] (*n* = 33). These strata are derived from fitted coefficients within this study rather than from published assignments, for the reason given in Supplementary Note S3.

### 3.7 A language-model proposer responds to the data without approaching the linear map

Five arms were compared, as described in Section 2.10, differing in what the proposal step receives: unchanged (A1, the blind arm); gene names replaced by randomised aliases; the perturbation-to-response pairing permuted; both; and a bounded description of the training responses placed in the prompt before the first structure is emitted. Arms are compared against each module’s own within-arm replicate distribution across seeds, which is the appropriate reference because reseeding alone produces substantial structural variation. Structures change when the proposer is shown the data. Across ten modules at five seeds, 48 of 49 structure-agreement pairs between the blind and data-aware arms fall below their own module’s within-arm replicate median (Fig. 5a). Permuting which response belongs to which perturbation leaves the proposal inside the replicate range. Replacing gene names collapses agreement to between 0.064 and 0.204 of the replicate level, as expected when names are the only input the blind proposal receives. The effect is larger where the blind arm has less to work with: relative to the blind arm, held-out score is higher by a mean 35.9% on the six modules given a generic context sentence (5 of 6 higher) and by 11.5% on three curated modules with informative gene names (1 of 3). A fourth curated module includes two scoreable folds and is excluded from that contrast.

**Fig 5.**
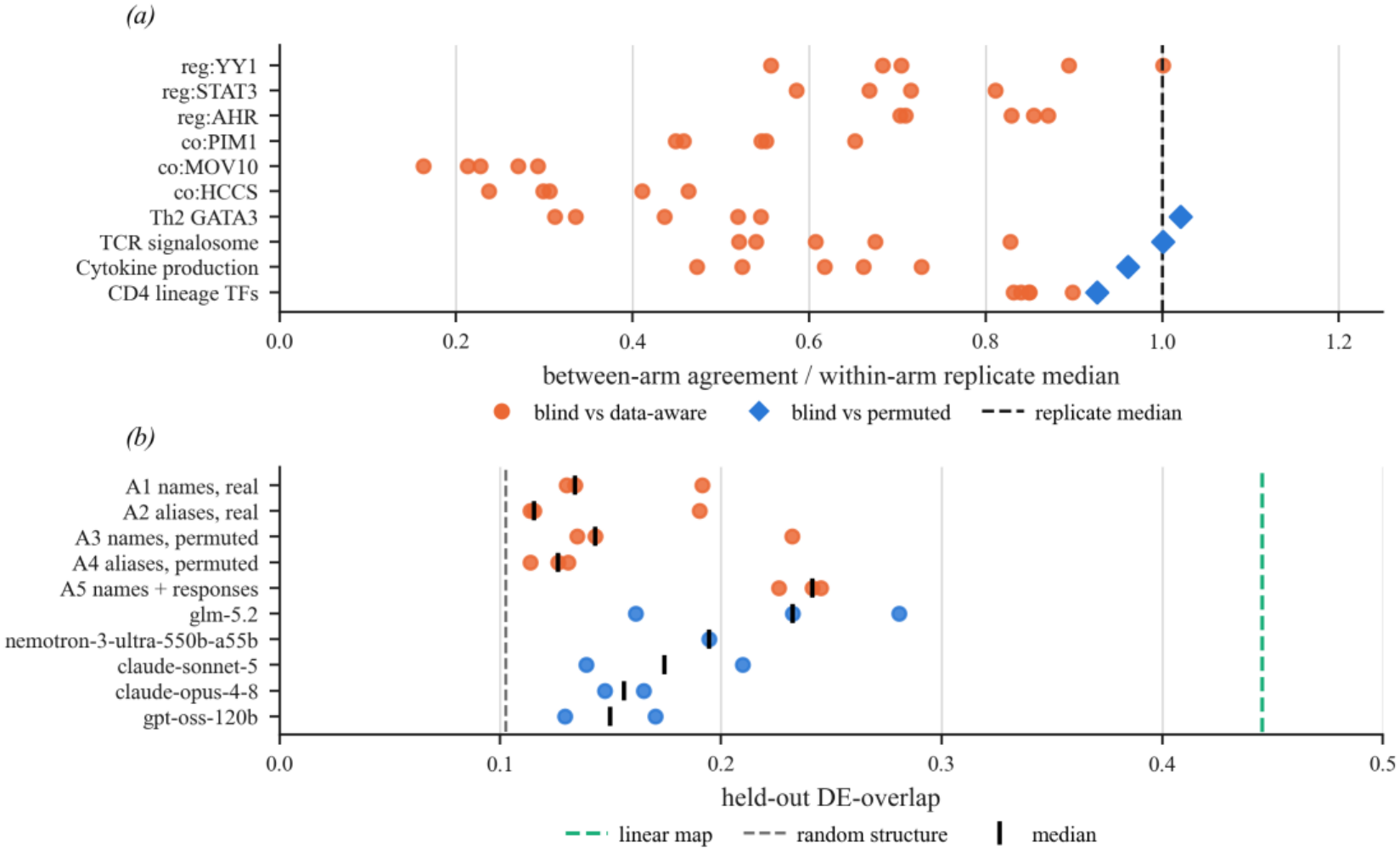
Structures change with the data; no arm approaches the linear map. (a) Between-arm structure agreement, expressed as a fraction of each module’s own within-arm replicate median so that modules of very different agreement can be read on one axis. One series gives one point per seed for the blind arm against the same proposer shown the response data (A1 against A5); the other gives the blind arm against the same proposer on permuted perturbation labels (A1 against A3), one point per module as a mean over seeds, which is available on four modules. Seeing the data moves the structure further than a replicate seed does; permuting the data does not. (b) Held-out DE-overlap on the primary module for all five arms of this proposer and for every model on the proposer panel, the two groups separated by colour and named on the axis, with each row’s median marked, against a random structure at matched edge count and the regularised linear map. The mark is a median across runs, not the arm mean quoted in the text: on the unchanged arm the three-seed mean is 0.1518, and the median is 0.1339. The permuted-data arm appears as a row rather than a reference line.

On the primary module, no arm approaches the linear map: the unchanged arm reaches a three-seed mean of 0.1518, below its own permuted arm at 0.1700 and only slightly above a random structure at 0.1027, compared with a linear map at 0.4451. Across five models from four families, median scores range from 0.1498 to 0.2326, and all fall far below the linear baseline (Table 8, Fig. 5b; all runs are listed in Supplementary Table S5). None of the differences among models is established: the permuted reference interval spans 0.1005 to 0.2435 on three seeds, panel entries rest on one to three runs each, and the unchanged arm falling below its own permuted arm indicates noise exceeding the effect sought.

**Table 8.**
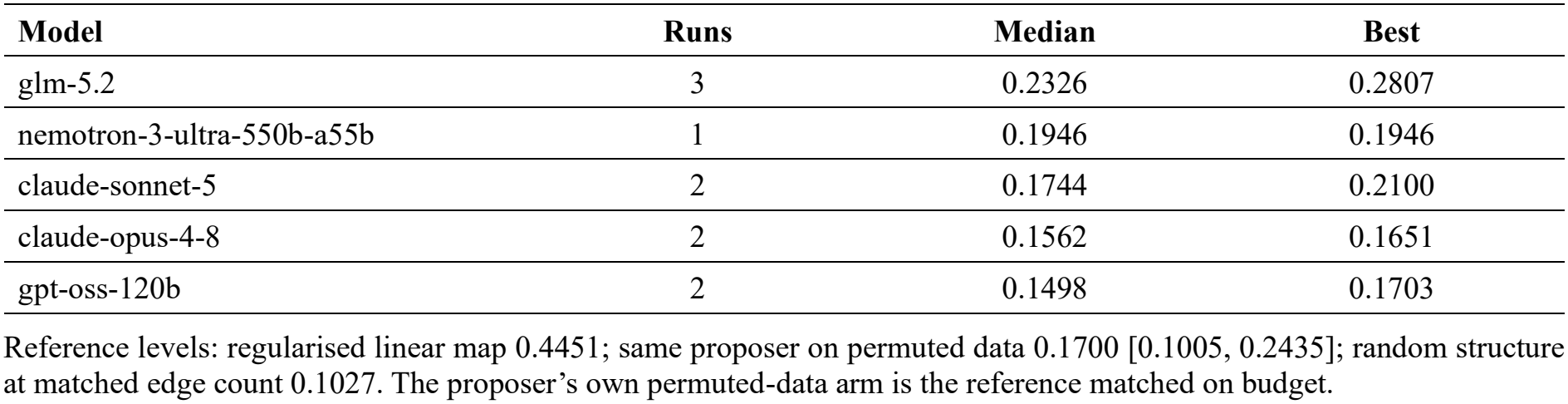
Proposer panel on the primary module.

| **Model** | **Runs** | **Median** | **Best** |
|---|---|---|---|
| glm-5.2 | 3 | 0.2326 | 0.2807 |
| nemotron-3-ultra-550b-a55b | 1 | 0.1946 | 0.1946 |
| claude-sonnet-5 | 2 | 0.1744 | 0.2100 |
| claude-opus-4-8 | 2 | 0.1562 | 0.1651 |
| gpt-oss-120b | 2 | 0.1498 | 0.1703 |

Reference levels: regularised linear map 0.4451; same proposer on permuted data 0.1700 [0.1005, 0.2435]; random structure at matched edge count 0.1027. The proposer’s own permuted-data arm is the reference matched on budget.

## 4. Discussion

Searching a space of structures and then scoring the best structure found on the same folds is a selection procedure, and the size of the resulting bias is what this study measures. An in-sample structure search achieves a median score of 88% of its real-data score on data where the perturbation-to-response pairing is destroyed. It beats a regularised linear map on 11 of 12 modules with nothing to recover. This is the familiar problem of selection bias in performance estimation, which has long been characterised [30– 32] and for which permutation testing is a textbook remedy [33–35]. The control is nonetheless absent from current practice in this area, and the gap it exposes on real data is large. Comparing a searched structure against a distribution of independently drawn random structures understates the null in proportion to search size, because the search reports a maximum while the reference reports a draw. Here the two references differ by more than the effect being measured, which is the regime in which the omission changes a conclusion rather than widening an interval. The remedy is inexpensive and narrow: an analysis reporting what a search over structures achieves should also report the same search on permuted data at a matched budget, and should state the budget. These results also bear on a current claim about mechanistic discovery. Recent work argues that passive data underdetermines mechanism, that intervention breaks the degeneracy, and that the operative constraint is therefore data efficiency under adaptive experimental design [25], an argument with theoretical support in the identifiability literature [36,37]. That work has been developed on controlled and simulated systems where experiments can be designed adaptively. The setting here is the complementary one: fixed, non-adaptive interventional biology under realistic noise, and in it the interventions available in a genome-scale atlas do not break the degeneracy sufficiently for a search over interpretable structures to recover predictive signal. This is consistent with the gap that interventional causal discovery benchmarks report between synthetic and real data [42,43], and with the finding that networks recovered from the predictions of current perturbation models do not match those recovered from measured data [19].

No structure source beats a regularised linear map on these data. The statement rests on two measurements with different reach: the strongest out-of-fold search pooled across 47 held-out folds from all twelve informative modules, 0.1655 below the linear map with an interval excluding zero; and four further sources, evaluated on the two of those modules that carry them, none of which exceeds the linear map once its edge set is chosen without sight of the scored response. That statement is scoped to this atlas, this bounded grammar, this metric, and modules on which the linear baseline itself carries signal. It does not establish that interpretable mechanistic modelling of regulation is unproductive, that language models cannot propose useful structure, or that a different model class would fail. Logic-based and Boolean formalisms synthesised by constraint solving [21,22] and fitted by optimisation [23] remain untested against this protocol, as do dynamical formulations evaluated on time-resolved rather than steady-state data. The result does, however, bear on how such models are assessed. Canonical immunological structure compiled into this grammar predicts held-out responses at 0.1211 against a random-structure null at its own size of 0.1092. Agreement with curated annotation [49] and held-out predictive performance are therefore distinct axes: the one structure built entirely from curated relationships is among the weakest predictors in the comparison. Validating a proposed mechanism on annotation agreement therefore does not establish whether it predicts, which matters because annotation agreement is a dominant evaluation axis in regulatory network inference benchmarks [42,44,45]. Several independent measurements converge on the same description of the primary atlas: its response matrix is well modelled as a few shared response programmes plus noise and poorly modelled as arising from a sparse causal graph. No purely structural generator reproduces its signature at any density or topology, while a structureless low-rank surrogate reproduces it closely. The account also explains why structures that fit the training data equally well carry little information about held-out responses, with 107 structures within 5% of the best training loss yielding held-out scores ranging from 0.188 to 0.304. It aligns with the observation that much of the measurable variation in perturbation screens is systematic rather than perturbation-specific [16], and with the related report that current models collapse toward dense, similar response patterns across perturbations [19].

The low-rank description has two limits. First, the K562 atlas does not carry the signature, so low rank is not a general property of perturbation response matrices. Second, effective rank is not the number of components needed to predict: a truncated map does not recover the full ridge score across modules, while improving on it on three modules. Because the second atlas lacks the signature yet additive baselines still win there, low rank does not explain the general difficulty of beating simple baselines. The low-rank description is therefore a partial explanation of a result on one atlas. Structures change when the proposer is shown response data, measured against a permutation control that leaves them inside the replicate range, on 48 of 49 seed pairs. Accuracy does not reach the baseline: on the primary module the unchanged arm scores below its own permuted arm, and no model in the panel separates from the proposer’s permuted-data level. This is relevant to two literatures that approach the question differently. Work proposing language models as mechanism generators has inferred generalisation from principles rather than memorisation, based on the character of the models produced [24]. Observational work on gene-level tasks finds that model performance correlates with the amount of research attention a gene has received, with hallucinations concentrated where annotation is sparse [28]. The design here intervenes directly on the input, holding the data fixed while removing names, and holding names fixed while destroying the data. The proposer uses both, and neither produces structures that approach the linear map. That is the same conclusion reached by contrastive evaluation of language-model perturbation reasoning, in which fluent mechanistic rationales accompany predictions at chance [27], obtained through a different manipulation.

The main limitations of this study concern its scale: the primary evaluation rests on a single atlas, and only twelve modules were informative. The nested out-of-fold comparison rests on a median of 3.5 scoreable folds per module and thus has correspondingly little power per module, which is why the pooled fold-level estimate, rather than the module count, carries the interval. Module source and module size are perfectly confounded, since every regulon module comprises 40 genes with 39 or 40 perturbations, and every co-response module comprises 20 with 20 perturbations, so neither can be estimated apart from the other. Five of the seven causal structure learning methods available for this comparison [36,38–41] could not be applied to the primary atlas in its distributed form, which holds one summary row per intervention rather than per-cell observations within each intervention environment. GEARS was run with default hyperparameters and was not tuned. The genetic-interaction stratification uses a partition derived within this study. Whether module properties predict achievable performance remains an open question.

## 5. Conclusions

Interpretable structural models of gene regulation do not predict held-out perturbation responses better than a regularised linear map on a genome-scale CD4+ T cell Perturb-seq atlas, regardless of whether the structure is specified from immunological knowledge, proposed by a language model, inferred from the response matrix or found by search. Pooled across 47 held-out folds from the twelve informative modules, the strongest out-of-fold search scored 0.1655 below the linear map. The in-sample search that appears to contradict this achieves most of its score on data with the perturbation-to-response pairing destroyed, so the quantity it estimates is selection over the search space rather than a bound on what structure can recover. Reports of what a structure search achieves should include the same search applied to permuted data at matched budget. A random-structure distribution estimates a different quantity and understates the null in proportion to the search size; in the data studied here, the two differ by more than the effect being measured. The response matrix of this atlas is well described by a few shared response programmes plus noise, and poorly by a sparse causal graph. This description is specific to the primary atlas, because the K562 atlas does not carry the signature. A language-model proposer changes its structures when shown the response data, but no arm or model in the panel approaches the linear map. These results are scoped to one atlas, one bounded grammar and one metric. They do not show that mechanistic modelling of regulation is unproductive, and Boolean and dynamical formalisms remain untested against this protocol. They do show that a proposed mechanism should be judged on held-out prediction against a regularised linear map, since agreement with curated annotation does not establish that it predicts.

## CRediT authorship contribution statement

Anees Ahmed Mahaboob Ali: Conceptualization, Data curation, Formal analysis, Investigation, Methodology, Validation, Writing – original draft, Writing – review and editing. Radhakrishnan Delhibabu: Supervision, Validation, Writing – review and editing. Everette Jacob Remington Nelson: Project administration, Resources, Supervision, Validation, Writing – review and editing. All authors read and approved the final version of the manuscript.

## Declaration of generative AI and AI-assisted technologies in the manuscript preparation process

During the preparation of this work, the authors used Claude (Anthropic) for language editing and refinement of author-written text, and for writing the analysis code to the authors’ specifications. No text or figure content was generated de novo by the tool; all AI-assisted text was applied to author-written material. After using the tool, the authors reviewed, verified, and edited all AI-assisted output as needed, and take full responsibility for the content, accuracy, and integrity of the published article.

## Data availability

The two atlases analysed in this study are publicly available. The differential-expression summary statistics used here for the primary atlas are deposited by its authors at the CZ Virtual Cell Models platform [62]; the underlying sequencing data are in the NCBI Gene Expression Omnibus under accession GSE314342 [63]. The combinatorial atlas count matrix is in the same archive under accession GSE133344 [64]. The combinatorial atlas publication’s own supplementary tables S5 and S9 [6], examined in Supplementary Note S3, are available as supplementary material to that study and in PMC6746554; they are not redistributed here. The analysis code, the per-module response matrices and the pseudobulked K562 matrix it reads, and every result file underlying the tables and figures are archived at Zenodo [65]; the deposited matrices are sufficient to re-run any analysis without obtaining either atlas. The code is also available at https://github.com/ahmedanees-m/mmc under the MIT licence.

## Supplementary material

**Supplementary Material**. Supplementary Notes S1–S4 (module assembly, the deposited form of the primary atlas, the published interaction subtypes and the proposer prompts and repair loop), Figs. S1–S3 and Tables S1–S5.

## Acknowledgements

The authors gratefully acknowledge Vellore Institute of Technology, Vellore, India, for access to computational resources and for the institutional support under which this study was carried out.

