## Supplementary material for "Structure search inflates the apparent performance of interpretable gene regulatory models on genetic perturbation data"


#### Contents


Supplementary Note S1. Module assembly

Supplementary Note S2. The deposited form of the primary atlas, and what it rules out

Supplementary Note S3. The published genetic-interaction subtype assignments

Supplementary Note S4. The proposer prompts, the decoding parameters and the repair loop

Figures S1 to S3

Tables S1 to S5


#### Supplementary Note S1. Module assembly

Modules are assembled mechanically from the atlas by two procedures, screened against three pre-set thresholds, and then fixed. The procedure is implemented in the accompanying repository.

##### S1.1 Regulon candidates

One candidate is proposed per transcription factor in the CollecTRI regulon collection. For each factor, the targets retained are those measured in the atlas, and the factor itself is added to its own module. A factor is carried forward only if it has at least 6 measured targets and if at least 2 genes of the module, counting the factor, were themselves perturbed, since a fold is a held-out perturbation and a module with fewer than two perturbed members cannot be scored. Where a regulon exceeds the 40-gene cap, the perturbed targets are kept first and the remainder truncated. The cap matches the scalability limit of DCDI, one of the methods considered in Supplementary Note S2. Factors are taken in decreasing order of target count and the first 40 candidates are kept.

##### S1.2 Co-response candidates

The second procedure groups genes by the correlation of their response profiles across perturbations. Responses are centred per gene and scaled by the per-gene standard deviation, with the divisor matched to the covariance so that the diagonal of the resulting matrix is exactly 1 and its entries are correlations. Each gene is scored by its summed absolute correlation to the other genes, excluding itself, and the gene with the largest such sum seeds the first module. The 19 most strongly correlated genes not already used join it, to a module size of 20. Used genes are removed, and the procedure repeats, to at most 20 modules. Seeds are chosen by summed absolute correlation rather than by variance, since variance selects the noisiest gene rather than one participating in a shared programme.

##### S1.3 The power screen

Every candidate from either procedure is screened against three thresholds, all fixed before any candidate was assembled: at least 8 perturbations, at least 30 differential-expression entries, and at least 8 scoreable folds. A fold is scoreable when the held-out perturbation has at least one differentially expressed gene inside the module, since the evaluation metric is undefined otherwise. Of 59 candidates assembled, 40 from regulons and 19 from co-response, 28 pass: 10 of the regulon candidates and 18 of the co-response candidates. Among the 31 that fail, 28 fail on scoreable folds, 26 on differential-expression entries and 1 on perturbation count. The counts overlap because a candidate can fail on more than one threshold. The regulon procedure loses most of its candidates, which is consistent with regulons being assembled from prior annotation rather than from the atlas’s own response structure.

##### S1.4 The reserved set

Five of the 18 passing co-response modules were drawn by uniform sampling without replacement and held out of the main comparison. The draw was made before any of these modules was scored and selected coresponse_ELP2, coresponse_NELFCD, coresponse_SRSF10, coresponse_TADA1 and coresponse_TUFM. These five are not part of any comparison reported here.

##### S1.5 The curated modules

Four modules are added to the mechanically assembled set. Th2_GATA3, TCR_signalosome, and CD4_lineage_TFs are fixed regulator and target lists derived from the immunological literature and are recorded as such in the accompanying repository. Cytokine_production is not specified that way. It is derived from the atlas, and its 28 genes are the output of the following rule, applied once and then fixed. The readouts are the 10 genes, from a 21-gene cytokine and chemokine panel, that the largest number of perturbations move at a false discovery rate of 0.10. The candidate regulators are all perturbations that significantly affect a panel gene, excluding the panel genes themselves and self-effects. Each candidate is scored by the number of distinct panel genes it moves multiplied by its specificity, where specificity is the count of its significant panel entries divided by the number of genes it moves anywhere in the transcriptome. Candidates carried by canonical immunology or by the receptor and signalosome literature form a backbone, from which the 6 with the broadest cytokine effect are kept. The remaining candidates are restricted to those moving at least 50 genes, which removes knockdowns too weak for a specificity ratio to carry meaning, and then to those below the 90th percentile of that count, which removes the broadly pleiotropic; the 12 with the broadest cytokine effect are kept. The two lists give 18 regulators, and with the readouts 28 genes. The regulators are ATP5F1A, BATF, CARMIL2, CD28, IL2RB, INO80B, MALT1, PGS1, PNPT1, PPP1R11, RB1CC1, RFT1, RNF20, STK11, TBX21, TUFM, UBR4 and VARS2; the readouts are CCL3, CCL4, CCL5, CSF2, CXCL8, IFNG, IL2, IL3, IL5 and IL22. Every one of the 28 was perturbed in the atlas, so the module carries 28 perturbations. The gene list is recorded in the repository beside the other three, so the module can be rebuilt without the store it was derived from.

#### Supplementary Note S2. The deposited form of the primary atlas, and what it rules out

Seven interventional causal-discovery methods are available through scp_infer for this comparison: GIES, DCDI, Bicycle, AVICI, SDCD, GRNBoost2 and Mean Difference. Five of the seven cannot be run on the modules of the primary atlas. scp_infer takes an AnnData of cells by genes carrying a per-cell perturbation label. GIES, DCDI, Bicycle, AVICI and SDCD all estimate their scores from a population of observations inside each intervention environment. The primary atlas, as deposited, does not provide that. Its manifest records it as derived from GWCD4i.DE_stats.h5ad, carrying log fold change, adjusted p value and z score for each of 33 983 perturbation records against 10 282 genes: one summary row per intervention, in three cell states. GIES comes closest to running and still cannot. Its Gaussian score requires a non-singular covariance, and one row per environment gives a sample size equal to the number of variables. The two methods that do not require a per-cell population, GRNBoost2 and Mean Difference, are run on the primary atlas. This is a property of the method class rather than of any implementation: methods requiring a population of observations per intervention environment cannot be applied to an atlas distributed as differential-expression summaries. The raw sequencing records behind the atlas are deposited separately, and GSE314342 carries bulk RNA-seq tables rather than a per-cell count matrix, so recovering per-cell observations per intervention would mean rebuilding the atlas from raw reads. That is a separate pipeline from the one benchmarked here, which takes each source in the form its authors deposited it.

#### Supplementary Note S3. The published genetic-interaction subtype assignments

A stratification by the published epistasis and suppression subtypes is not possible, because the published record carries no per-pair subtype assignment. The combinatorial atlas publication is Norman et al., Science 365 (2019) 786–793, doi:10.1126/science.aax4438, and its supplementary material is available from the publisher and in PubMed Central under PMC6746554. That material comprises tables S1 to S9 and a supplementary PDF. The category names appear in none of the nine workbooks, including their shared string tables and headers. It mentions the concepts in prose and never as an assignment per gene pair. What it does publish is the continuous features from which the categories were derived. Its table S9 carries 125 doubles with 16 numeric columns: the published fitness interaction score, the two Theil-Sen coefficients, their norm and log ratio, the differential-expression counts, and the distance-correlation family. Its table S5 carries gene-level interaction scores and profile correlations over 6 658 distinct gene pairs across 116 genes, plus the self-pairs. Every column in both is numeric and none is categorical. The categories cannot be reconstructed from a published rule. The supplementary methods describe an adaptation of OneSENSE using UMAP over these features. The number of clusters was fixed by qualitative judgement, described by the authors as an assessment of the tradeoff between interpretability and granularity, and the projection shown was selected from 10,000 random seed iterates. A grouping produced by a seed-dependent embedding with a hand-chosen cluster count has no deterministic rule behind it and cannot be regenerated from the published data even in principle. The only fully specified numeric criterion in those methods, an asymmetry above 1.25 together with an interaction score of 3 or more, is an annotation used to orient arrows in a figure rather than the classification itself, and applied to the published table it selects 1 of the 125 doubles.

The analysis is therefore reported against the quantities the source does publish. No comparison is made against the published labels, because they do not support one. The stratification the main text reports instead is derived within this study from the fitted additive coefficients of each double, under rules fixed before the comparison: a pair is suppressive when the sum of its two coefficients falls in the bottom tertile, synergistic when that sum falls in the top tertile, neomorphic when its deviation from the additive fit falls in the top decile, and epistatic when the asymmetry between its two coefficients falls in the bottom tertile while the sum is at or above the lower tertile; everything else is additive. Over the 131 scoreable doubles, this gives 36 synergistic, 33 suppressive, 33 additive, 15 epistatic and 14 neomorphic pairs. These strata are a partition of this study’s own fit, not a reconstruction of the published categories, and are reported as such. Counts of 30 synergy, 12 suppression, 8 redundancy, 13 neomorphism and 9 epistasis that appear in secondary summaries sum to 72, whereas the supplement carries 125 doubles and no labels.

#### Supplementary Note S4. The proposer prompts, the decoding parameters and the repair loop

The language-model proposer is treated as one of several structural sources, so what was shown and how its reply was decoded belong to the comparison rather than to the implementation. This note reproduces the prompts verbatim, states the decoding parameters, and gives the schema and the repair loop that turn a reply into a scored structure. One prompt, one schema and one retry path serve every model and every module, and nothing is tuned per model, which is what makes the panel a statement about the models rather than about prompt engineering. Section S4.7 names the deposited file carrying each element.

##### S4.1 The system prompt

A single system prompt serves every model, every module, the proposal call and the repair call. It is reproduced verbatim:

```
You are the structure proposer for a mechanistic model-discovery loop over CD4+
T-cell gene regulation. Given a module gene list and biological context,
express a gene-regulatory circuit as a ModelSpec: genes, signed edges
(regulator, target, sign +1 or -1), and rules (a bounded sum of product-terms
over sigmoid gates for each target). A rule has AT MOST 3 terms, and each term
has AT MOST 3 regulators, so a target has at most 9 regulators; if a target has
more candidate regulators than that, include only the most important. Default
each rule to a single additive term; use a product-term gate only when non-
monotone logic is required. You set structure and logic form only; an optimizer
sets all magnitudes, so do not emit parameter values. Every regulator named in
a rule term must have a corresponding edge into that target. A term's
regulators is a list of gene-name strings; put any per-term gate sign in an
optional signs object mapping a regulator to +1 or -1. Example: {"genes": ["A",
"B", "C"], "edges": [{"regulator": "A", "target": "C", "sign": 1},
```

```
{"regulator": "B", "target": "C", "sign": -1}], "rules": {"C": {"terms":
[{"regulators": ["A", "B"], "signs": {"B": -1}}]}}}. Begin with a single line
starting 'Rationale:' giving one sentence on the key structural choice, then
emit the ModelSpec as one JSON object inside a single fenced json block and
nothing else.
```

The prompt states the grammar’s bounds explicitly, requires an edge for every regulator a rule term names, forbids parameter values, and fixes the reply’s shape as one line of rationale followed by a single fenced JSON object. It carries one worked example of the target shape on three abstract gene names, so that the shape is unambiguous without any biology being supplied with it.

#### S4.2 The proposal and repair messages

The proposal call sends the following user message, with the braced fields substituted:

```
Module genes: {module_genes}

Biological context:
{context}

Each of these genes is knocked down in the data and the model must predict
every knockdown's effect, so the structure has to span the module: give every
gene at least one regulator, and give every gene that acts as a regulator
outgoing edges to the genes it controls. Prefer a connected circuit that covers
the whole module over a sparse chain, while keeping each rule within the
grammar bounds.
```

The repair call sends:

```
Module genes: {current.genes}

Biological context:
{context}

Current model (ModelSpec JSON):
{current.to_json()}

Structural residuals to address:
{residual_summary}

Propose the smallest structural edit that addresses them (flip a sign, add or
remove an edge, add a regulator, or escalate a rule to a product-term gate).
```

The biological context field is a written paragraph for two of the curated modules, CD4_lineage_TFs and TCR_signalosome. For every other module, the primary module among them, it is the single sentence “Module <name> in CD4+ T cells.”, and in the alias arm it is replaced by “A set of genes measured in a perturbation experiment. Gene identities are withheld.” The current-model field is the serialised structure being repaired, and the structural-residuals field is the summary described in S4.5.

#### S4.3 Decoding and the transport retry path

Two providers serve the panel and both are driven through one interface. On the Anthropic path the model is claude-opus-4-8 unless overridden, adaptive thinking is enabled with the effort control set to high, and the token budget for a structure call is 20,000; sampling temperature is not set, so the service default applies. On the OpenAI-compatible path, which serves the models hosted on the NVIDIA endpoint, the same system and user messages are posted to the chat-completions route with temperature 0, a token budget of 20,000 and a request timeout of 900 s. The timeout is sized for the slowest panel model, a structure proposal being a 20,000-token structured generation rather than a chat turn. A call returning a retryable status, namely 408, 409, 425, 429, 500, 502, 503 or 504, or failing at the transport layer, is retried to a maximum of four attempts in total with the delay doubling from 2 s. The client counts calls, transport retries and failures per model, and those counts are recorded with each run in the deposited panel records under results/proposer/. Both the content and the reasoning_content fields of a reply are read, reasoning first, because three of the panel models place the whole answer in reasoning_content and leave content empty, so a client reading only content would record a model that had answered as having returned nothing.

##### S4.4 The structure schema and the parse-and-retry path

A reply is accepted only when a JSON object can be extracted from it and that object validates. Extraction takes the first fenced json block, falling back to the first brace-delimited object in the text. Validation requires that gene names be unique; that every edge’s regulator and target be genes of the module and its sign be +1 or −1; that every rule be keyed by a gene of the module; that a rule carry one to three terms and a term one to three regulators; that every regulator named in a rule term have an edge into that term’s target; and that any per-term gate sign name a regulator of that term and take the value +1 or −1. A term’s regulators are also accepted as objects pairing a regulator with a sign, which are split into a name list and a sign map, so that the shape a model naturally emits validates without a retry. What the schema does not require is the converse of the edge condition: an edge need not be read by any rule. An edge list may therefore carry edges that reach no prediction, which is the caveat attached to the edge counts in Table S5. A parse or validation failure is returned to the model. The rejection reason is appended to the same user message and the call is repeated, to a maximum of three attempts, after which the run is recorded as having produced no valid structure. A schema retry issues a fresh call and is counted in the call total, while a transport retry is counted on its own, so a model that needed three attempts to emit a valid structure is distinguishable from one that needed a single attempt.

##### S4.5 The repair loop

Each iteration fits the current structure with eight random starts at 300 iterations, labels every measured entry, reads the structural residuals and asks for one structural edit. An entry is labelled structural only when all three of the following hold: the observed response is at least 0.5 in absolute value; the lowest-loss fit neither predicts its sign correctly nor comes within 0.5 of its value; and at least half the starts predict its sign wrongly. Everything else is labelled parametric and is withheld from the proposer, since a parametric residual is the optimiser’s to resolve and is not a statement about the structure.

The summary passed to the repair call opens with the line “Structural residuals (knockdown, target: model delta vs observed delta):” and then gives the twelve structural entries of largest absolute gap, one per line, in the form

```
- <perturbed gene> knockdown on <readout>: model <signed value, 2 dp>, observed
<signed value, 2 dp> (<pattern>)
```

The pattern is wrong_sign when both the prediction and the observation exceed 0.5 in absolute value and their signs differ, missing_effect when the prediction is below 0.3 and the observation above 0.7, spurious_effect when the prediction is above 0.7 and the observation below 0.3, and magnitude otherwise. A closing line reports the best loss, the spread across starts and the number of starts. When no entry is labelled structural the summary says so instead and the loop stops. The loop runs at most four iterations and stops early on the first iteration if there is no structural residual. Across iterations, it retains the structures within 0.2 of the best loss, up to five of them, and the structure it freezes is that set’s lowest-loss member. The loop never reads a cell state other than the training state, and it can be restricted to a subset of perturbations; the panel and arm runs do not restrict it, so a proposed structure is fixed having seen every perturbation in the module’s training state, and only its parameters are refitted per fold afterwards by the common comparison harness. That is the in-sample exposure the main text records for this source.

##### S4.6 Redaction in the alias arm

Gene symbols reach the model through four channels: the gene list in the proposal message; the biological context; the serialised structure in the repair message, which carries names in its gene list, its edges and its rule keys; and the residual summary, which names a perturbation and a readout on every line. The alias arm substitutes in all four. Substitution is longest-symbol-first with word boundaries, so that IL2RB is consumed before IL2 can match inside it; naive replacement would turn IL2RB into an alias for IL2 followed by RB and leak both identities. Aliases are assigned in a seed-dependent random order, so that no alias becomes a name of its own across seeds. A check written independently of the substitution code scans the assembled prompt surface for any surviving symbol, is asserted before any arm runs, and is recorded per run in the deposited result files; an arm whose surface still carries a symbol is aborted rather than scored.

##### S4.7 Where each element is deposited

The system prompt and both user messages are in mmc/shared/llm.py. The biological context strings are in mmc/loop/run.py and, for the arms, in scripts/run_proposer_arms.py. Decoding, the transport retry path and the call accounting are in mmc/loop/providers.py. The structure schema is in mmc/grammar/model_spec.py. The diagnostic gate is in mmc/fit/fit_structural.py, the residual summary in mmc/loop/residuals.py, the loop in mmc/loop/run.py and the ensemble in mmc/loop/ensemble.py. The redaction substitution and its independent check are in mmc/loop/anonymize.py. Per-run records, each carrying the run’s edge list, score, iteration count and redaction audit, are in results/proposer/. The block of training-response summary inserted in the fifth proposer arm is specified in the Materials and methods rather than in a deposited script; its per-run records are in results/proposer/arms_a1_to_a5.json.

#### Supplementary figures

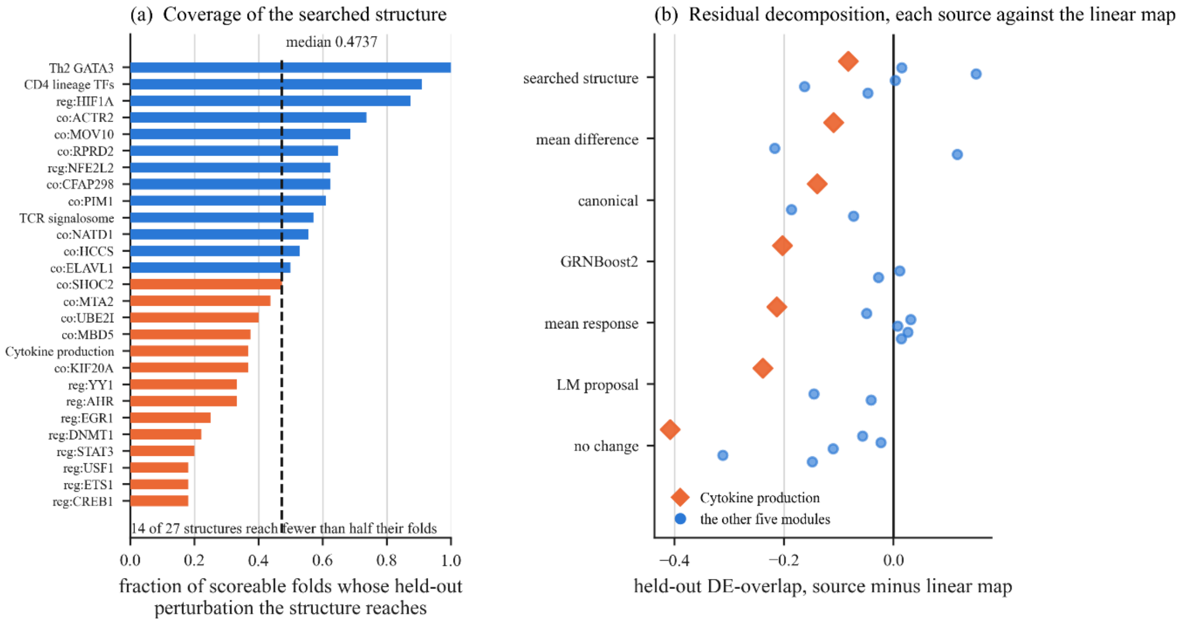



**Figure S1.** Coverage and the residual decomposition. (a) For each searched structure, the fraction of that module’s scoreable folds whose held-out perturbation the structure actually reaches, that is, whose perturbed gene is a regulator in the structure. The 27 structures are those of the main comparison, so the five modules reserved in Supplementary Note S1.4 are excluded. The median is 0.4737 and 14 of 27 structures reach fewer than half their folds, which bounds how much of the held-out signal any structural arm could explain. (b) Each structure source against the regularised linear map on the same folds, after the response is rescored against the perturbation-specific residual. Six of the seven modules the decomposition was applied to are plotted; the seventh carries two scoreable folds and was set aside before scoring. No source sits above zero on the primary module.

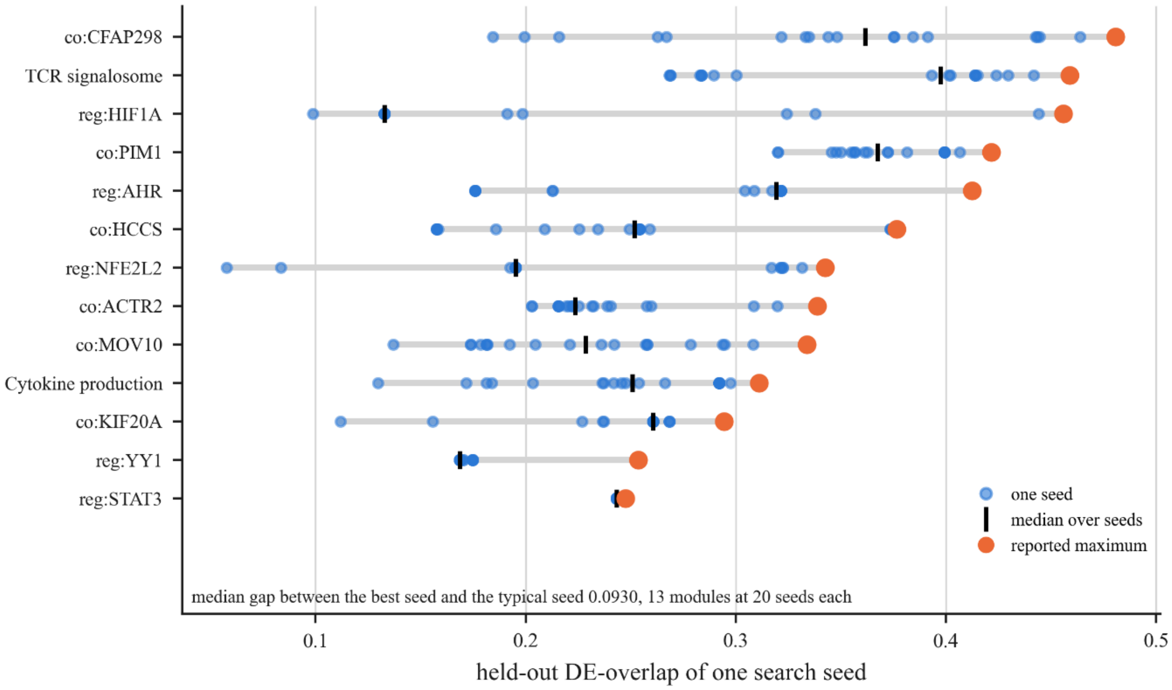


**Figure S2.** The reported search maximum against the spread it is drawn from. One point per search seed, with each module’s median marked and the maximum, which is the number the comparison reports, highlighted. The median gap between the best seed and the typical seed is 0.0930 over 13 modules at twenty seeds each.

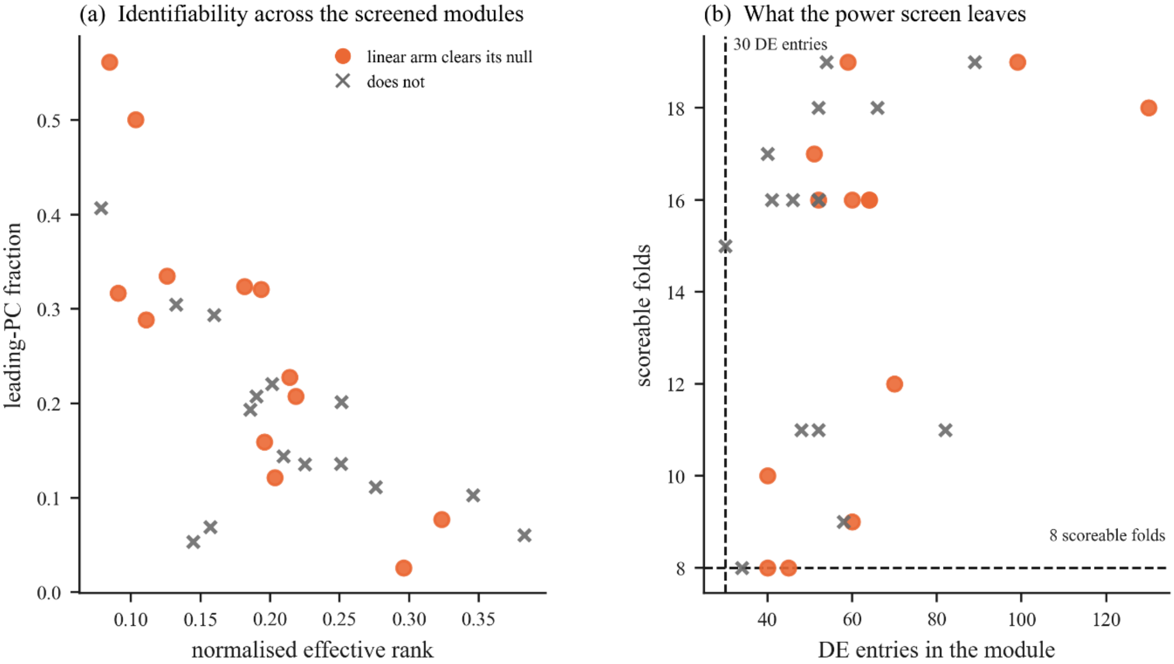


**Figure S3.** Per-module diagnostics across the screened set. All 28 modules that passed the power screen, with the 13 on which the regularised linear map clears its own 95th-percentile null marked. (a) Normalised effective rank against leading-PC fraction. (b) Differential-expression entries against scoreable folds, with two of the three pre-set screen thresholds drawn; the third, at least 8 perturbations, is met by every module shown.

### Supplementary tables

**Table S1.** Every candidate module that passed the power screen, with the searched structure as the screening pass scored it at three seeds. The screen itself is pre-set: at least 8 perturbations, at least 30 differential-expression entries and at least 8 scoreable folds. The final column records whether the regularised linear map exceeds the module’s own 95th-percentile random-structure null, which is the criterion that defines the informative set.

| Module | Genes | Perts | DE entries | Scoreable folds | Eff. rank (norm.) | Leading PC | Linear | Searched | Null p95 | Clears |
| --- | --- | --- | --- | --- | --- | --- | --- | --- | --- | --- |
| coresponse_ACTR2 | 20 | 20 | 99 | 19 | 0.084 | 0.562 | 0.1936 | 0.3388 | 0.1934 | yes |
| coresponse_CFAP298 | 20 | 20 | 60 | 16 | 0.296 | 0.026 | 0.1618 | 0.4458 | 0.1382 | yes |
| coresponse_ELAVL1 | 20 | 20 | 66 | 18 | 0.160 | 0.293 | 0.0895 | 0.2835 | 0.1278 | no |
| coresponse_ELP2 | 20 | 20 | 52 | 16 | 0.323 | 0.077 | 0.1336 | 0.1925 | 0.1045 | yes |
| coresponse_HCCS | 20 | 20 | 51 | 17 | 0.218 | 0.208 | 0.1284 | 0.2541 | 0.0994 | yes |
| coresponse_KIF20A | 20 | 20 | 59 | 19 | 0.194 | 0.321 | 0.0996 | 0.2607 | 0.0983 | yes |
| coresponse_MBD5 | 20 | 20 | 52 | 16 | 0.186 | 0.193 | 0.0668 | 0.2268 | 0.0981 | no |
| coresponse_MOV10 | 20 | 20 | 64 | 16 | 0.182 | 0.324 | 0.1973 | 0.2756 | 0.1348 | yes |
| coresponse_MTA2 | 20 | 20 | 46 | 16 | 0.251 | 0.136 | 0.0761 | 0.2493 | 0.0826 | no |
| coresponse_NATD1 | 20 | 20 | 52 | 18 | 0.251 | 0.202 | 0.0586 | 0.2033 | 0.0872 | no |
| coresponse_NELFCD | 20 | 20 | 52 | 16 | 0.201 | 0.221 | 0.0758 | 0.2424 | 0.0996 | no |
| coresponse_PIM1 | 20 | 20 | 130 | 18 | 0.103 | 0.500 | 0.3350 | 0.4215 | 0.3012 | yes |
| coresponse_RPRD2 | 20 | 20 | 40 | 17 | 0.346 | 0.103 | 0.0265 | 0.2396 | 0.0846 | no |
| coresponse_SHOC2 | 20 | 20 | 54 | 19 | 0.132 | 0.305 | 0.0838 | 0.2809 | 0.0932 | no |
| coresponse_SRSF10 | 20 | 20 | 89 | 19 | 0.276 | 0.111 | 0.1102 | 0.3502 | 0.1609 | no |
| coresponse_TADA1 | 20 | 20 | 41 | 16 | 0.383 | 0.060 | 0.0597 | 0.2557 | 0.1050 | no |
| coresponse_TUFM | 20 | 20 | 64 | 16 | 0.214 | 0.228 | 0.1727 | 0.2813 | 0.1297 | yes |
| coresponse_UBE2I | 20 | 20 | 30 | 15 | 0.190 | 0.207 | 0.0296 | 0.1754 | 0.0714 | no |
| regulon_AHR | 40 | 40 | 60 | 9 | 0.126 | 0.335 | 0.1975 | 0.3214 | 0.0993 | yes |
| regulon_CREB1 | 40 | 40 | 82 | 11 | 0.145 | 0.053 | 0.0981 | 0.2147 | 0.1174 | no |
| regulon_DNMT1 | 40 | 39 | 58 | 9 | 0.157 | 0.069 | 0.0840 | 0.3121 | 0.1046 | no |
| regulon_EGR1 | 40 | 40 | 34 | 8 | 0.225 | 0.135 | 0.0411 | 0.2948 | 0.0570 | no |
| regulon_ETS1 | 40 | 40 | 48 | 11 | 0.078 | 0.407 | 0.0319 | 0.2431 | 0.0725 | no |
| regulon_HIF1A | 40 | 40 | 40 | 8 | 0.196 | 0.159 | 0.0857 | 0.4558 | 0.0747 | yes |
| regulon_NFE2L2 | 40 | 40 | 45 | 8 | 0.111 | 0.289 | 0.0925 | 0.3315 | 0.0840 | yes |
| regulon_STAT3 | 40 | 40 | 40 | 10 | 0.203 | 0.122 | 0.1726 | 0.2432 | 0.0534 | yes |
| regulon_USF1 | 40 | 40 | 52 | 11 | 0.210 | 0.144 | 0.0239 | 0.1524 | 0.0633 | no |
| regulon_YY1 | 40 | 40 | 70 | 12 | 0.091 | 0.317 | 0.1066 | 0.1749 | 0.0917 | yes |

28 modules; 13 clear their own null at this budget.

**Table S2.** Search budget sensitivity. Scores at five and at twenty search seeds, with the signal-free comparison at twenty; Table 3 of the main text carries the signal-free arm at three seeds as well. The search maximises a leave-one-out objective at a cheaper fit budget and the selected structure is then rescored at the reporting budget, so a larger seed budget can return a structure that rescores lower: on coresponse_PIM1 the twenty-seed search selects a different twelve-edge structure from the five-seed search and rescores at 0.4215 against 0.4331.

| Module | Linear | Searched, 5 seeds | Searched, 20 seeds | Edges, 20 seeds | Null p95, 20 seeds | Clears at 20 | Signal destroyed, 20 seeds |
| --- | --- | --- | --- | --- | --- | --- | --- |
| Cytokine_production | 0.4451 | 0.2920 | 0.3111 | 8 | 0.1195 | yes | 0.2730 |
| TCR_signalosome | 0.3929 | 0.4336 | 0.4590 | 8 | 0.3246 | yes | 0.5042 |
| coresponse_ACTR2 | 0.1936 | 0.3388 | 0.3388 | 18 | 0.1934 | yes | 0.4411 |
| coresponse_CFAP298 | 0.1618 | 0.4477 | 0.4808 | 12 | 0.1355 | yes | 0.3922 |
| coresponse_HCCS | 0.1284 | 0.2816 | 0.3764 | 10 | 0.0994 | yes | 0.3007 |
| coresponse_KIF20A | 0.0996 | 0.2607 | 0.2944 | 9 | 0.1073 | no | not run |
| coresponse_MOV10 | 0.1973 | 0.2961 | 0.3339 | 12 | 0.1348 | yes | 0.3394 |
| coresponse_PIM1 | 0.3350 | 0.4331 | 0.4215 | 12 | 0.3012 | yes | 0.4685 |
| regulon_AHR | 0.1975 | 0.3214 | 0.4123 | 9 | 0.1013 | yes | 0.3193 |
| regulon_HIF1A | 0.0857 | 0.4558 | 0.4558 | 13 | 0.0747 | yes | 0.3184 |
| regulon_NFE2L2 | 0.0925 | 0.3315 | 0.3424 | 7 | 0.0886 | yes | 0.2095 |
| regulon_STAT3 | 0.1726 | 0.2432 | 0.2476 | 3 | 0.0534 | yes | 0.2429 |
| regulon_YY1 | 0.1066 | 0.1749 | 0.2536 | 4 | 0.0917 | yes | 0.2243 |

**Table S3.** Identifiability diagnostics per module in each of the three cell states the atlas provides. The normalised effective rank is the effective rank divided by the number of perturbations, so it is comparable across module shapes. The final column gives the perturbation-specific component against the shared one.

| Module | State | Perts | Eff. rank | Eff. rank (norm.) | Leading PC | Specific / shared |
| --- | --- | --- | --- | --- | --- | --- |
| CD4_lineage_TFs | Rest | 32 | 5.842 | 0.183 | 0.159 | 4.201 |
| CD4_lineage_TFs | Stim8hr | 32 | 5.754 | 0.180 | 0.202 | 1.924 |
| CD4_lineage_TFs | Stim48hr | 32 | 6.608 | 0.207 | 0.176 | 5.222 |
| Cytokine_production | Rest | 27 | 3.428 | 0.127 | 0.271 | 14.217 |
| Cytokine_production | Stim8hr | 28 | 3.639 | 0.130 | 0.276 | 1.336 |
| Cytokine_production | Stim48hr | 28 | 3.293 | 0.118 | 0.437 | 1.288 |
| TCR_signalosome | Rest | 11 | 2.663 | 0.242 | 0.257 | 24.707 |
| TCR_signalosome | Stim8hr | 11 | 1.597 | 0.145 | 0.654 | 0.989 |
| TCR_signalosome | Stim48hr | 11 | 1.373 | 0.125 | 0.620 | 1.410 |
| Th2_GATA3 | Rest | 7 | 1.831 | 0.262 | 0.559 | 1.568 |
| Th2_GATA3 | Stim8hr | 7 | 1.486 | 0.212 | 0.288 | 1.959 |
| Th2_GATA3 | Stim48hr | 7 | 1.580 | 0.226 | 0.455 | 3.728 |
| coresponse_ACTR2 | Rest | 20 | 4.675 | 0.234 | 0.185 | 7.842 |
| coresponse_ACTR2 | Stim8hr | 20 | 1.689 | 0.084 | 0.562 | 2.997 |
| coresponse_ACTR2 | Stim48hr | 20 | 2.106 | 0.105 | 0.331 | 6.002 |
| coresponse_CFAP298 | Rest | 19 | 3.398 | 0.179 | 0.366 | 37.288 |
| coresponse_CFAP298 | Stim8hr | 20 | 5.917 | 0.296 | 0.026 | 7.815 |
| coresponse_CFAP298 | Stim48hr | 19 | 6.144 | 0.323 | 0.219 | 8.684 |
| coresponse_ELAVL1 | Rest | 19 | 3.900 | 0.205 | 0.304 | 5.141 |
| coresponse_ELAVL1 | Stim8hr | 20 | 3.190 | 0.160 | 0.293 | 4.736 |
| coresponse_ELAVL1 | Stim48hr | 20 | 6.589 | 0.329 | 0.100 | 4.930 |
| coresponse_HCCS | Rest | 20 | 2.427 | 0.121 | 0.455 | 24.494 |
| coresponse_HCCS | Stim8hr | 20 | 4.370 | 0.218 | 0.208 | 15.247 |
| coresponse_HCCS | Stim48hr | 19 | 5.427 | 0.286 | 0.181 | 7.326 |
| coresponse_KIF20A | Rest | 20 | 4.330 | 0.216 | 0.246 | 18.590 |
| coresponse_KIF20A | Stim8hr | 20 | 3.872 | 0.194 | 0.321 | 12.908 |
| coresponse_KIF20A | Stim48hr | 20 | 4.300 | 0.215 | 0.165 | 36.338 |
| coresponse_MBD5 | Rest | 20 | 4.517 | 0.226 | 0.199 | 26.857 |
| coresponse_MBD5 | Stim8hr | 20 | 3.710 | 0.186 | 0.193 | 16.619 |
| coresponse_MBD5 | Stim48hr | 19 | 4.523 | 0.238 | 0.261 | 12.868 |
| coresponse_MOV10 | Rest | 20 | 1.501 | 0.075 | 0.564 | 18.685 |
| coresponse_MOV10 | Stim8hr | 20 | 3.631 | 0.182 | 0.324 | 5.239 |
| coresponse_MOV10 | Stim48hr | 20 | 3.682 | 0.184 | 0.298 | 6.407 |
| coresponse_MTA2 | Rest | 19 | 4.766 | 0.251 | 0.264 | 14.352 |
| coresponse_MTA2 | Stim8hr | 20 | 5.019 | 0.251 | 0.136 | 7.767 |
| coresponse_MTA2 | Stim48hr | 19 | 2.872 | 0.151 | 0.343 | 8.218 |
| coresponse_NATD1 | Rest | 20 | 5.213 | 0.261 | 0.215 | 5.784 |
| coresponse_NATD1 | Stim8hr | 20 | 5.024 | 0.251 | 0.202 | 3.933 |
| coresponse_NATD1 | Stim48hr | 20 | 4.673 | 0.234 | 0.224 | 15.043 |
| coresponse_PIM1 | Rest | 20 | 5.831 | 0.292 | 0.117 | 7.213 |
| coresponse_PIM1 | Stim8hr | 20 | 2.069 | 0.103 | 0.500 | 6.379 |
| coresponse_PIM1 | Stim48hr | 18 | 2.784 | 0.155 | 0.345 | 8.119 |
| coresponse_RPRD2 | Rest | 20 | 3.608 | 0.180 | 0.271 | 10.010 |
| coresponse_RPRD2 | Stim8hr | 20 | 6.921 | 0.346 | 0.103 | 8.805 |
| coresponse_RPRD2 | Stim48hr | 19 | 4.061 | 0.214 | 0.263 | 7.309 |
| coresponse_SHOC2 | Rest | 19 | 4.704 | 0.248 | 0.163 | 10.645 |
| coresponse_SHOC2 | Stim8hr | 20 | 2.648 | 0.132 | 0.305 | 5.818 |
| coresponse_SHOC2 | Stim48hr | 18 | 2.884 | 0.160 | 0.331 | 7.303 |
| coresponse_UBE2I | Rest | 20 | 4.927 | 0.246 | 0.166 | 11.536 |
| coresponse_UBE2I | Stim8hr | 20 | 3.804 | 0.190 | 0.207 | 21.283 |
| coresponse_UBE2I | Stim48hr | 19 | 5.208 | 0.274 | 0.094 | 13.282 |
| regulon_AHR | Rest | 39 | 7.625 | 0.196 | 0.104 | 7.714 |
| regulon_AHR | Stim8hr | 40 | 5.033 | 0.126 | 0.335 | 5.509 |
| regulon_AHR | Stim48hr | 38 | 4.254 | 0.112 | 0.343 | 7.655 |
| regulon_CREB1 | Rest | 39 | 3.862 | 0.099 | 0.214 | 11.257 |
| regulon_CREB1 | Stim8hr | 40 | 5.793 | 0.145 | 0.053 | 28.630 |
| regulon_CREB1 | Stim48hr | 39 | 6.603 | 0.169 | 0.088 | 55.167 |
| regulon_DNMT1 | Rest | 38 | 5.502 | 0.145 | 0.202 | 17.646 |

| Module | State | Perts | Eff. rank | Eff. rank (norm.) | Leading PC | Specific / shared |
| --- | --- | --- | --- | --- | --- | --- |
| regulon_DNMT1 | Stim8hr | 39 | 6.125 | 0.157 | 0.069 | 25.423 |
| regulon_DNMT1 | Stim48hr | 38 | 7.128 | 0.188 | 0.184 | 13.869 |
| regulon_EGR1 | Rest | 39 | 6.422 | 0.165 | 0.150 | 9.760 |
| regulon_EGR1 | Stim8hr | 40 | 9.004 | 0.225 | 0.135 | 35.807 |
| regulon_EGR1 | Stim48hr | 39 | 7.745 | 0.199 | 0.160 | 30.343 |
| regulon_ETS1 | Rest | 40 | 4.674 | 0.117 | 0.161 | 14.589 |
| regulon_ETS1 | Stim8hr | 40 | 3.134 | 0.078 | 0.407 | 4.680 |
| regulon_ETS1 | Stim48hr | 40 | 5.754 | 0.144 | 0.203 | 20.357 |
| regulon_HIF1A | Rest | 39 | 7.001 | 0.180 | 0.098 | 4.940 |
| regulon_HIF1A | Stim8hr | 40 | 7.834 | 0.196 | 0.159 | 18.309 |
| regulon_HIF1A | Stim48hr | 38 | 7.099 | 0.187 | 0.163 | 37.023 |
| regulon_NFE2L2 | Rest | 39 | 6.060 | 0.155 | 0.209 | 21.481 |
| regulon_NFE2L2 | Stim8hr | 40 | 4.430 | 0.111 | 0.289 | 5.287 |
| regulon_NFE2L2 | Stim48hr | 39 | 6.799 | 0.174 | 0.177 | 11.614 |
| regulon_STAT3 | Rest | 39 | 7.901 | 0.203 | 0.150 | 6.272 |
| regulon_STAT3 | Stim8hr | 40 | 8.130 | 0.203 | 0.122 | 24.825 |
| regulon_STAT3 | Stim48hr | 38 | 3.141 | 0.083 | 0.371 | 17.699 |
| regulon_USF1 | Rest | 39 | 8.238 | 0.211 | 0.147 | 33.401 |
| regulon_USF1 | Stim8hr | 40 | 8.388 | 0.210 | 0.144 | 23.186 |
| regulon_USF1 | Stim48hr | 39 | 6.177 | 0.158 | 0.188 | 32.495 |
| regulon_YY1 | Rest | 39 | 5.057 | 0.130 | 0.164 | 20.189 |
| regulon_YY1 | Stim8hr | 40 | 3.631 | 0.091 | 0.317 | 2.326 |
| regulon_YY1 | Stim48hr | 38 | 4.519 | 0.119 | 0.211 | 13.140 |

81 module-state combinations.

**Table S4.** The full generator sweep. Each row is one simulated variant, placed against the two diagnostics the atlas shows on that module. A variant is accepted only when both errors fall inside the tolerances fixed before the sweep.

| Module | Generator | Topology | Edges | Rank | Shared weight | Eff. rank rel. error | Leading-PC abs. error | Accepted |
| --- | --- | --- | --- | --- | --- | --- | --- | --- |
| Cytokine_production | structural | | 12 | | 0.0 | 2.3829 | 0.2369 | no |
| Cytokine_production | structural | | 24 | | 0.0 | 2.3049 | 0.2239 | no |
| Cytokine_production | structural | | 48 | | 0.0 | 1.8235 | 0.1921 | no |
| Cytokine_production | structural | | 84 | | 0.0 | 2.0144 | 0.1979 | no |
| Cytokine_production | structural[uniform] | uniform | 48 | | 0.0 | 1.8235 | 0.1921 | no |
| Cytokine_production | structural[hub] | hub | 48 | | 0.0 | 2.3106 | 0.2313 | no |
| Cytokine_production | structural[scale_free] | scale_free | 48 | | 0.0 | 2.4170 | 0.2474 | no |
| Cytokine_production | structural[modular] | modular | 48 | | 0.0 | 2.5081 | 0.2473 | no |
| Cytokine_production | structural | | | | 0.0 | 2.3049 | 0.2239 | no |
| Cytokine_production | structural+lowrank | | | | 0.5 | 2.0887 | 0.2089 | no |
| Cytokine_production | structural+lowrank | | | | 1.0 | 1.3641 | 0.1676 | no |
| Cytokine_production | structural+lowrank | | | | 2.0 | 0.2397 | 0.0803 | no |
| Cytokine_production | structural+lowrank | | | | 4.0 | 0.2723 | 0.0393 | no |
| Cytokine_production | structural+lowrank | | | | 8.0 | 0.4109 | 0.1507 | no |
| Cytokine_production | lowrank | | | 1 | | 0.2491 | 0.0197 | no |
| Cytokine_production | lowrank | | | 2 | | 0.0428 | 0.0022 | yes |
| Cytokine_production | lowrank | | | 3 | | 0.0741 | 0.0011 | yes |
| Cytokine_production | lowrank | | | 4 | | 0.0511 | 0.0021 | yes |
| Cytokine_production | lowrank | | | 6 | | 0.0167 | 0.0008 | yes |
| CD4_lineage_TFs | structural | | 12 | | 0.0 | 1.2953 | 0.1720 | no |
| CD4_lineage_TFs | structural | | 48 | | 0.0 | 1.3027 | 0.1793 | no |
| CD4_lineage_TFs | structural | | 99 | | 0.0 | 1.0705 | 0.1349 | no |
| CD4_lineage_TFs | structural[uniform] | uniform | 99 | | 0.0 | 1.0705 | 0.1349 | no |
| CD4_lineage_TFs | structural[hub] | hub | 99 | | 0.0 | 1.3483 | 0.1611 | no |
| CD4_lineage_TFs | structural[scale_free] | scale_free | 99 | | 0.0 | 1.1917 | 0.1308 | no |
| CD4_lineage_TFs | structural[modular] | modular | 99 | | 0.0 | 1.0048 | 0.1454 | no |
| CD4_lineage_TFs | structural | | | | 0.0 | 1.3027 | 0.1793 | no |
| CD4_lineage_TFs | structural+lowrank | | | | 0.5 | 1.3081 | 0.1696 | no |
| CD4_lineage_TFs | structural+lowrank | | | | 1.0 | 1.1303 | 0.1363 | no |
| CD4_lineage_TFs | structural+lowrank | | | | 2.0 | 0.2030 | 0.0373 | no |
| CD4_lineage_TFs | structural+lowrank | | | | 4.0 | 0.4622 | 0.1001 | no |
| CD4_lineage_TFs | structural+lowrank | | | | 8.0 | 0.6323 | 0.2204 | no |
| CD4_lineage_TFs | lowrank | | | 1 | | 0.0596 | 0.0563 | no |
| CD4_lineage_TFs | lowrank | | | 2 | | 0.1175 | 0.0243 | yes |

| Module | Generator | Topology | Edges | Rank | Shared weight | Eff. rank rel. error | Leading-PC abs. error | Accepted |
| --- | --- | --- | --- | --- | --- | --- | --- | --- |
| CD4_lineage_TFs | lowrank | | | 3 | | 0.1048 | 0.0213 | yes |
| CD4_lineage_TFs | lowrank | | | 4 | | 0.1406 | 0.0162 | yes |
| CD4_lineage_TFs | lowrank | | | 6 | | 0.0852 | 0.0028 | yes |
| TCR_signalosome | structural | | 12 | | 0.0 | 1.5309 | 0.4521 | no |
| TCR_signalosome | structural | | 19 | | 0.0 | 1.7745 | 0.5195 | no |
| TCR_signalosome | structural | | 33 | | 0.0 | 1.6647 | 0.4301 | no |
| TCR_signalosome | structural[uniform] | uniform | 12 | | 0.0 | 1.5309 | 0.4521 | no |
| TCR_signalosome | structural[hub] | hub | 12 | | 0.0 | 2.2510 | 0.5605 | no |
| TCR_signalosome | structural[scale_free] | scale_free | 12 | | 0.0 | 1.1942 | 0.5229 | no |
| TCR_signalosome | structural[modular] | modular | 12 | | 0.0 | 1.4265 | 0.4945 | no |
| TCR_signalosome | structural | | | | 0.0 | 1.7745 | 0.5195 | no |
| TCR_signalosome | structural+lowrank | | | | 0.5 | 1.6010 | 0.4912 | no |
| TCR_signalosome | structural+lowrank | | | | 1.0 | 1.3280 | 0.4397 | no |
| TCR_signalosome | structural+lowrank | | | | 2.0 | 0.6887 | 0.3200 | no |
| TCR_signalosome | structural+lowrank | | | | 4.0 | 0.1249 | 0.0918 | no |
| TCR_signalosome | structural+lowrank | | | | 8.0 | 0.0849 | 0.0314 | yes |
| TCR_signalosome | lowrank | | | 1 | | 0.1162 | 0.0884 | no |
| TCR_signalosome | lowrank | | | 2 | | 0.0287 | 0.0126 | yes |
| TCR_signalosome | lowrank | | | 3 | | 0.0316 | 0.0085 | yes |
| TCR_signalosome | lowrank | | | 4 | | 0.0018 | 0.0056 | yes |
| TCR_signalosome | lowrank | | | 6 | | 0.0003 | 0.0025 | yes |
| coresponse_ACTR2 | structural | | 12 | | 0.0 | 2.4376 | 0.4873 | no |
| coresponse_ACTR2 | structural | | 48 | | 0.0 | 3.6558 | 0.5212 | no |
| coresponse_ACTR2 | structural | | 60 | | 0.0 | 3.5242 | 0.5151 | no |
| coresponse_ACTR2 | structural[uniform] | uniform | 12 | | 0.0 | 2.4376 | 0.4873 | no |
| coresponse_ACTR2 | structural[hub] | hub | 12 | | 0.0 | 3.0308 | 0.5151 | no |
| coresponse_ACTR2 | structural[scale_free] | scale_free | 12 | | 0.0 | 2.8055 | 0.4992 | no |
| coresponse_ACTR2 | structural[modular] | modular | 12 | | 0.0 | 2.0137 | 0.4992 | no |
| coresponse_ACTR2 | structural | | | | 0.0 | 3.6558 | 0.5212 | no |
| coresponse_ACTR2 | structural+lowrank | | | | 0.5 | 3.7512 | 0.5255 | no |
| coresponse_ACTR2 | structural+lowrank | | | | 1.0 | 3.6736 | 0.4830 | no |
| coresponse_ACTR2 | structural+lowrank | | | | 2.0 | 1.9817 | 0.2957 | no |
| coresponse_ACTR2 | structural+lowrank | | | | 4.0 | 0.3088 | 0.0986 | no |
| coresponse_ACTR2 | structural+lowrank | | | | 8.0 | 0.1400 | 0.0738 | no |
| coresponse_ACTR2 | lowrank | | | 1 | | 0.0556 | 0.0097 | yes |
| coresponse_ACTR2 | lowrank | | | 2 | | 0.0476 | 0.0013 | yes |
| coresponse_ACTR2 | lowrank | | | 3 | | 0.0488 | 0.0031 | yes |
| coresponse_ACTR2 | lowrank | | | 4 | | 0.0481 | 0.0002 | yes |
| coresponse_ACTR2 | lowrank | | | 6 | | 0.0293 | 0.0006 | yes |
| coresponse_HCCS | structural | | 12 | | 0.0 | 0.6475 | 0.1451 | no |
| coresponse_HCCS | structural | | 48 | | 0.0 | 0.7047 | 0.1460 | no |
| coresponse_HCCS | structural | | 60 | | 0.0 | 0.4979 | 0.1626 | no |
| coresponse_HCCS | structural[uniform] | uniform | 60 | | 0.0 | 0.4979 | 0.1626 | no |
| coresponse_HCCS | structural[hub] | hub | 60 | | 0.0 | 0.7659 | 0.1754 | no |
| coresponse_HCCS | structural[scale_free] | scale_free | 60 | | 0.0 | 0.4643 | 0.1534 | no |
| coresponse_HCCS | structural[modular] | modular | 60 | | 0.0 | 1.0130 | 0.1596 | no |
| coresponse_HCCS | structural | | | | 0.0 | 0.7047 | 0.1460 | no |
| coresponse_HCCS | structural+lowrank | | | | 0.5 | 0.7040 | 0.1513 | no |
| coresponse_HCCS | structural+lowrank | | | | 1.0 | 0.7105 | 0.1551 | no |
| coresponse_HCCS | structural+lowrank | | | | 2.0 | 0.7113 | 0.1570 | no |
| coresponse_HCCS | structural+lowrank | | | | 4.0 | 0.4628 | 0.0445 | no |
| coresponse_HCCS | structural+lowrank | | | | 8.0 | 0.1679 | 0.1123 | no |
| coresponse_HCCS | lowrank | | | 1 | | 0.0545 | 0.0859 | no |
| coresponse_HCCS | lowrank | | | 2 | | 0.1725 | 0.0437 | no |
| coresponse_HCCS | lowrank | | | 3 | | 0.1795 | 0.0542 | no |
| coresponse_HCCS | lowrank | | | 4 | | 0.1435 | 0.0451 | yes |
| coresponse_HCCS | lowrank | | | 6 | | 0.0752 | 0.0306 | yes |
| coresponse_PIM1 | structural | | 12 | | 0.0 | 2.9855 | 0.4532 | no |
| coresponse_PIM1 | structural | | 48 | | 0.0 | 2.9760 | 0.4412 | no |
| coresponse_PIM1 | structural | | 60 | | 0.0 | 3.5886 | 0.4584 | no |
| coresponse_PIM1 | structural[uniform] | uniform | 48 | | 0.0 | 2.9760 | 0.4412 | no |
| coresponse_PIM1 | structural[hub] | hub | 48 | | 0.0 | 1.8093 | 0.4484 | no |
| coresponse_PIM1 | structural[scale_free] | scale_free | 48 | | 0.0 | 1.8028 | 0.4482 | no |
| coresponse_PIM1 | structural[modular] | modular | 48 | | 0.0 | 2.2189 | 0.4617 | no |
| coresponse_PIM1 | structural | | | | 0.0 | 2.9760 | 0.4412 | no |
| coresponse_PIM1 | structural+lowrank | | | | 0.5 | 2.9476 | 0.4244 | no |
| coresponse_PIM1 | structural+lowrank | | | | 1.0 | 2.6569 | 0.4055 | no |
| coresponse_PIM1 | structural+lowrank | | | | 2.0 | 1.2683 | 0.2303 | no |
| coresponse_PIM1 | structural+lowrank | | | | 4.0 | 0.0736 | 0.0256 | yes |

| Module | Generator | Topology | Edges | Rank | Shared weight | Eff. rank rel. error | Leading-PC abs. error | Accepted |
|---|---|---|---|---|---|---|---|---|
| coresponse_PIM1 | structural+lowrank | | | | 8.0 | 0.2706 | 0.1492 | no |
| coresponse_PIM1 | lowrank | | | 1 | | 0.0700 | 0.0211 | yes |
| coresponse_PIM1 | lowrank | | | 2 | | 0.0238 | 0.0154 | yes |
| coresponse_PIM1 | lowrank | | | 3 | | 0.0573 | 0.0021 | yes |
| coresponse_PIM1 | lowrank | | | 4 | | 0.0272 | 0.0014 | yes |
| coresponse_PIM1 | lowrank | | | 6 | | 0.0018 | 0.0023 | yes |
| regulon_STAT3 | structural | | 12 | | 0.0 | 0.9029 | 0.0982 | no |
| regulon_STAT3 | structural | | 48 | | 0.0 | 0.7453 | 0.0983 | no |
| regulon_STAT3 | structural | | 120 | | 0.0 | 1.1101 | 0.1061 | no |
| regulon_STAT3 | structural[uniform] | uniform | 48 | | 0.0 | 0.7453 | 0.0983 | no |
| regulon_STAT3 | structural[hub] | hub | 48 | | 0.0 | 0.7091 | 0.0957 | no |
| regulon_STAT3 | structural[scale_free] | scale_free | 48 | | 0.0 | 0.9455 | 0.0972 | no |
| regulon_STAT3 | structural[modular] | modular | 48 | | 0.0 | 0.9536 | 0.0881 | no |
| regulon_STAT3 | structural | | | | 0.0 | 0.7453 | 0.0983 | no |
| regulon_STAT3 | structural+lowrank | | | | 0.5 | 0.7484 | 0.0929 | no |
| regulon_STAT3 | structural+lowrank | | | | 1.0 | 0.6982 | 0.0768 | no |
| regulon_STAT3 | structural+lowrank | | | | 2.0 | 0.1963 | 0.0302 | no |
| regulon_STAT3 | structural+lowrank | | | | 4.0 | 0.4773 | 0.1476 | no |
| regulon_STAT3 | structural+lowrank | | | | 8.0 | 0.6900 | 0.2477 | no |
| regulon_STAT3 | lowrank | | | 1 | | 0.2353 | 0.0571 | no |
| regulon_STAT3 | lowrank | | | 2 | | 0.0367 | 0.0385 | yes |
| regulon_STAT3 | lowrank | | | 3 | | 0.0791 | 0.0352 | yes |
| regulon_STAT3 | lowrank | | | 4 | | 0.1227 | 0.0303 | yes |
| regulon_STAT3 | lowrank | | | 6 | | 0.1191 | 0.0229 | yes |

127 variants across 7 modules, 30 accepted. The mixing-weight sweep records no edge count, so those rows leave the column blank; each sweep is built on its module’ mid-density structural variant, which its weight-zero row reproduces exactly. Tolerances: relative error on the effective rank below 0.15, absolute error on the leading-PC fraction below 0.05.

**Table S5.** Proposer panel, every model and every run. The held-out score is the differential-expression overlap on the primary module under the same protocol the main comparison uses.

| Model | Provider | Module | Run | Edges | Held-out DE-overlap |
|---|---|---|---|---|---|
| claude-opus-4-8 | anthropic | Cytokine_production | 1 | 62 | 0.1473 |
| claude-opus-4-8 | anthropic | Cytokine_production | 2 | 48 | 0.1651 |
| claude-sonnet-5 | anthropic | Cytokine_production | 1 | 55 | 0.2100 |
| claude-sonnet-5 | anthropic | Cytokine_production | 2 | 47 | 0.1389 |
| gpt-oss-120b | ngc | Cytokine_production | 1 | 35 | 0.1703 |
| gpt-oss-120b | ngc | Cytokine_production | 2 | 33 | 0.1293 |
| glm-5.2 | ngc | Cytokine_production | 1 | 78 | 0.2326 |
| nemotron-3-ultra-550b-a55b | ngc | Cytokine_production | 1 | 82 | 0.1946 |
| glm-5.2 | ngc | Cytokine_production | 2 | 108 | 0.2807 |
| glm-5.2 | ngc | Cytokine_production | 3 | 257 | 0.1615 |

10 runs. The edge count is the length of the compiled structure’ edge list. A rule in this grammar reads at most three product terms of at most three regulators, so at most nine regulators of any one target reach the prediction, and two of these runs list more than nine into a single target: the surplus edges are carried in the structure without being read by any rule. On the same module the regularised linear map reaches 0.4451 and a random structure at matched edge count reaches 0.1027.
